# The evolutionary fate of live birth depends on where it begins

**DOI:** 10.64898/2026.11.30.770373

**Authors:** Laura R. V. Alencar, Gustavo Burin, Saúl F. Domínguez-Guerrero, Liam J. Revell, Fabio A. Machado, Josef C. Uyeda, Harry W. Greene, Martha M. Muñoz

## Abstract

Key innovations are phenotypes thought to drive diversification. This view has rested on the assumption that repeated origins of the same phenotypic trait yield predictable evolutionary outcomes. However, the macroevolutionary consequences of traits traditionally considered key innovations are increasingly recognized as context dependent. Yet identifying the environmental, ecological, and historical conditions shaping these consequences remains a major empirical challenge. Here, we address this challenge by leveraging the more than 100 independent origins of live birth in lizards and snakes, a reproductive trait widely regarded as a key innovation. We show that the evolutionary fate of live birth depends on where it begins across lizards and snakes. Viviparity evolves rapidly and repeatedly in cold environments, but these lineages exhibit high turnover and low persistence. By contrast, origins in warm environments are rarer and arise more slowly, but once established, these lineages persist for millions of years. These distinct trajectories are reflected across multiple dimensions of biodiversity: cold-adapted viviparous lineages remain young, and clades locked in the cold-viviparous regime are rare and species-poor. Warm-adapted lineages are older and disproportionately represented by large-bodied, fossorial, and aquatic snakes. Finally, we show that even under similar thermal conditions, live birth reorganizes physiology differently in lizards and snakes. Our results show that each origin of live birth occupies a different position within a network of environmental, ecological, physiological, and historical interactions, exposing lineages to distinct evolutionary opportunities and constraints that shape their macroevolutionary fate. Traits traditionally considered key innovations should therefore be studied not as standalone drivers of diversification, but rather as components of evolutionary systems that shape biodiversity through time.

## Main Text

The Tree of Life expands when lineages originate and persist. Yet lineages differ dramatically in their ability to diversify and endure, giving rise to the uneven distribution of biodiversity across time and space (*1–3*). Key innovations, such as nectar spurs in angiosperms (*4*) and the hypocone in mammals (*5*), are phenotypes widely viewed as catalysts of biodiversity and are often invoked to explain these large-scale differences (*6–8*). By reshaping how organisms interact with their environment, these traits have been hypothesized to open new ecological opportunities and trigger bursts of speciation, phenotypic diversification, and ecological expansion (*9–12*). But traits often viewed as key innovations can also fail to produce clear signatures across the Tree of Life (*13*). Each origin of a phenotypic trait emerges under distinct environmental, ecological, and physiological conditions, exposing the same trait to different selective pressures (*6*, *14*). Consequently, the emergence of a trait does not necessarily imply the same macroevolutionary consequences across lineages. Ignoring this contingency can obscure when and why a phenotypic trait promotes diversification and persistence and limits our ability to understand the true contribution of key innovations to the generation of biodiversity.

Assessing the consequences of key innovations requires both repeated evolutionary origins and a shift from trait-centered explanations to the broader contexts in which phenotypes evolve. Viviparity, or live birth, stands out as one of the most replicated phenotypes often viewed as a key innovation, having arisen more than 200 times in Metazoa (*15–18*). Across its repeated origins, viviparity is often treated as an innovation resulting in consistent macroevolutionary consequences, typically linked to bursts of diversification (*19–21*). However, whether a phenotype promotes diversification and persistence across lineages depends on how the benefits and costs of that trait play out across environments. In viviparous species, embryos develop within the mother’s body, buffering them from environmental stress, enabling maternal control of developmental conditions, and reducing exposure to egg predators (*16*, *22–24*). But these advantages also come with substantial costs (*25*). Gestation is energetically demanding, changes thermoregulatory behavior, reduces mobility, and can increase the mother’s susceptibility to predation (*26–29*). In some environments, these costs can outweigh the benefits, limiting the persistence of viviparous lineages, whereas in others the costs may be offset and favor diversification (*18*, *25*, *26*, *28*). Because reversals to egg-laying appear rare, likely because re-evolving the underlying developmental machinery is challenging (*28*, *30–32*), environmental conditions can lock viviparous lineages into distinct evolutionary fates.

The origins of viviparity are overwhelmingly concentrated in lizards and snakes (squamates) (>115 times) (*18*, *22*, *33*), a vertebrate radiation comprising more than 12,000 species worldwide (*34*). Although viviparous squamates occur in a wide range of thermal environments, the evolution of live birth in the group is often interpreted as an adaptation to cold climates, where low temperatures would otherwise constrain embryo development (*23*, *32*, *35*). At the same time, however, viviparous squamates also occur in some of the warmest habitats on Earth, from tropical forests to deserts (*36*, *37*). Cold and warm environments differ in ways that extend beyond temperature alone. Cold regions tend to be climatically and geologically unstable (*38–40*), whereas warm regions are generally more stable but may impose higher energetic demands, competition, and predation pressure (*41*, *42*), especially on pregnant females (*26*, *28*). These environmental contrasts can alter the balance of costs and benefits associated with viviparity (*43*). Therefore, the repeated origins of viviparity across cold and warm environments provide a unique opportunity to test whether a trait often regarded as a key innovation yields predictable macroevolutionary outcomes.

Here, we reconstruct the evolution of live birth and environmental temperature across more than 6,000 species of lizards and snakes to explore how the thermal environment shapes the macroevolutionary consequences of viviparity. We discovered that the evolutionary fate of live birth depends on where it begins: viviparity rapidly evolves in cold environments, but soon collapses (high lineage turnover); whereas in warm regions it arises slowly but is more temporally durable (low turnover). These contrasting trajectories leave distinct ecological, physiological, and morphological signatures in their different settings. Our results demonstrate that environmental conditions channel phenotypes often regarded as key innovations along contrasting yet complementary trajectories in the build-up of biodiversity. We show that each origin of such a trait occupies a different position within a network of environmental, ecological, physiological, and historical interactions, generating distinct evolutionary opportunities and constraints that shape its macroevolutionary fate. More broadly, our study addresses the empirical and methodological challenges of investigating context-dependency in phenotypic evolution.

### Uneven origins of live birth

We classified 6,305 squamate species by reproductive mode (oviparous or viviparous) and thermal environment (*44*) to test whether live birth arises repeatedly as an adaptation to cold climates (Fig. 1a). Phylogenetic approaches treating temperature as either continuous (*45*) or discrete (*46*) converged on the same dominant pattern: transitions to viviparity become increasingly likely at lower temperatures, whereas reversions to oviparity are rare across all thermal environments (Fig. 1b, Table S1, Figs. S1-2). Together, these results identify low temperature as a major selective context for the repeated evolution of live birth, consistent with previous findings and the central prediction of the cold-climate hypothesis (*20*, *23*, *44*). Yet, the evolutionary history of viviparity in squamates is more diverse than this dominant pattern suggests. Using hidden-state models that account for unobserved heterogeneity in evolutionary rates, we also recovered independent origins of viviparity in warm environments (Fig. 1b), rather than exclusively through transitions from cold environments, as well as shifts of viviparous lineages between cold and warm environments (Fig. S1, Table S1). These results indicate that, although origins in cold environments dominate the evolution of viviparity, present-day viviparous lineages have arisen through multiple evolutionary routes linking reproductive mode and thermal conditions (Fig. 1c). Species-rich squamate radiations, including vipers, skinks, phrynosomatids, and liolaemid lizards, encompass many of these evolutionary routes (Fig. S1). Within these clades, viviparous lineages repeatedly shifted between warm and cold thermal conditions (Fig. S1), indicating that live birth does not invariably channel squamates into climatically restricted evolutionary trajectories or irreversible “cul-de-sacs” (*47*). These repeated transitions demonstrate that while viviparous lineages show increased origination in cold climates, viviparity itself does not impose a major constraint on subsequent transitions in thermal environments. Our results suggest that the macroevolutionary consequences of viviparity depend not only on where live birth originates, but also on the ability of viviparous lineages to shift across thermal conditions.

**Fig. 1.**
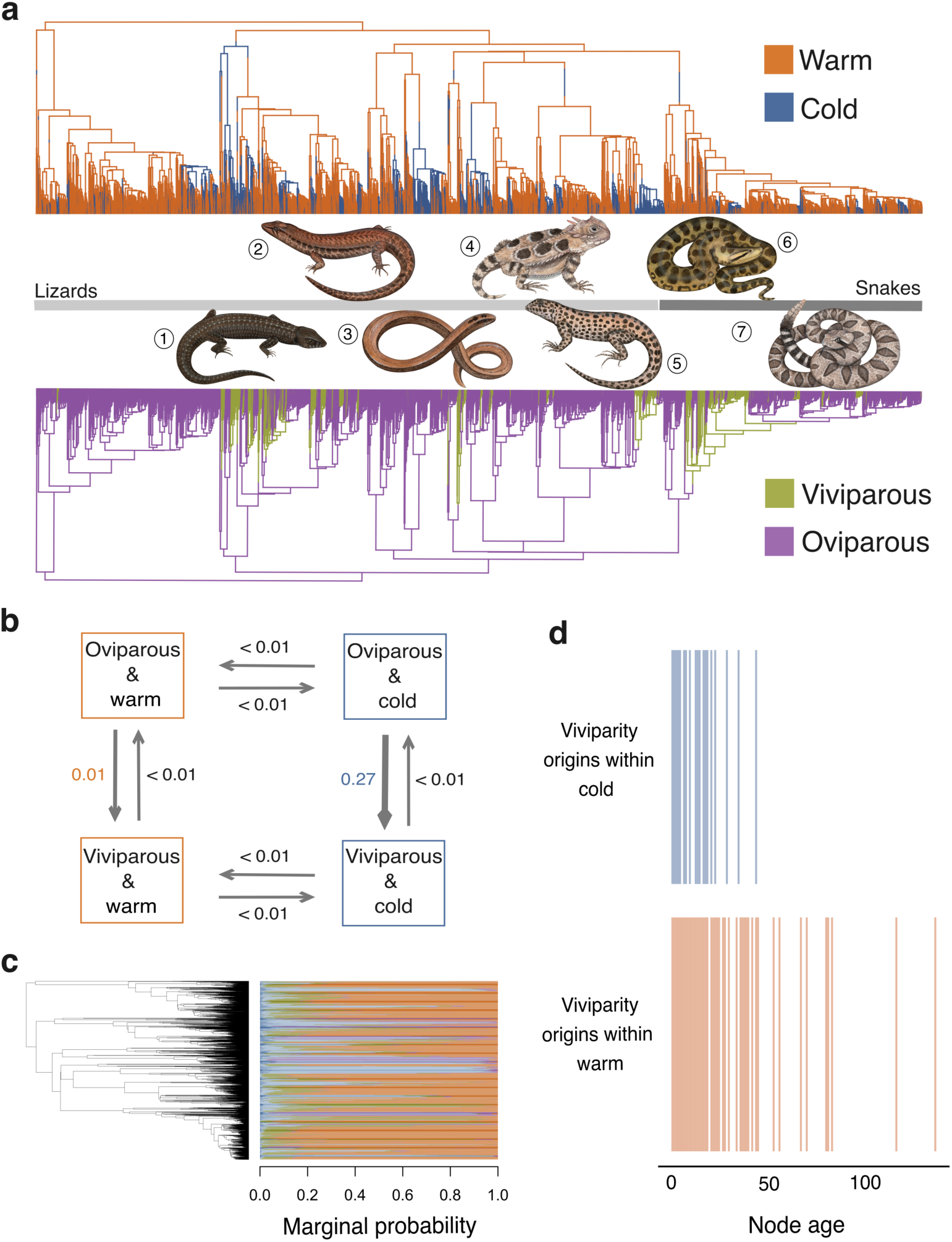
Viviparity arises predominantly in cold environments, with additional and rarer evolutionary pathways contributing to its history in squamates. **(A)** Distribution of reproductive mode (oviparous vs viviparous) and thermal environment (warm vs cold) across the squamate phylogeny. Inside, the squamate images represent viviparous species from different lineages: 1. *Lepidophyma gaigeae*, 2. *Oligosoma ornatum*, 3. *Anguis fragilis*, 4. *Phrynosoma orbiculare*, 5. *Liolaemus* leopardinus, 6. *Eunectes murinus*, 7. *Crotalus atrox*. Illustrations by Julie Johnson (Life Science Studios). (B) Dominant evolutionary pathway to viviparity, showing frequent origins of viviparity in cold environments and, to a lesser extent, in warm environments. (C) Alternative evolutionary routes linking reproductive mode and thermal environment in squamates (see also Fig. S1). These include transitions between warm and cold environments within and between reproductive modes, as well as occasional reversals between oviparity and viviparity. Colors indicate the marginal probability of each tip belonging to each hidden state, illustrating the distribution of alternative evolutionary routes across the phylogeny. (D) Timing of viviparity origins in cold and warm environments, summarized from stochastic character map reconstructions. Each tile represents at least one reconstructed transition within a one-million-year interval.

Using stochastic character maps generated under the best hidden-state model, we identified the most recent ancestral shift in reproductive mode or thermal environment for each squamate species. This approach allowed us to infer when and under which conditions extant lineages originated (see Supplementary Text). Although viviparity recurrently evolves in cold environments, the lineages arising under these conditions are substantially younger than those in warm environments (Fig. 1d, Fig. S3). The younger ages of cold-associated viviparity origins might initially suggest that viviparity in squamates originated earlier in warm environments.

Alternatively, this pattern also supports that cold-associated viviparous lineages frequently arise but are rarely long-lived. If older cold-associated lineages are repeatedly lost through extinction, then reconstructions based solely on extant species would disproportionately recover recent cold-environment origins even if deeper ones once existed. We therefore asked whether differences in diversification dynamics could explain this pattern.

### Environment shapes live birth evolution

Key innovations are often expected to boost diversification by opening access to new ecological opportunities (*5*, *10*, *21*). However, these consequences may vary across environmental conditions and through different stages of lineage diversification. We tested this idea using complementary approaches that capture different temporal layers (*1*, *48–50*). Closer to the present, tip rates show that viviparity is significantly associated with elevated diversification in both cold and warm environments (Table S2), yet these effects are weak, with rate distributions overlapping across reproductive modes and thermal contexts (Fig. S4). Rather than representing a pervasive consequence of live birth, faster recent diversification is concentrated in a small number of rapidly radiating clades, primarily vipers and Andean liolaemids (Fig. S5), both of which are also associated with other putative drivers of diversification (*3*, *51*).

We then turned to deeper evolutionary timescales, where macroevolutionary signatures reflect not only speciation, but also long-term lineage persistence and extinction. We used hidden-state-dependent diversification models to compare diversification dynamics across lineages differing in reproductive mode and thermal environment, while relaxing the assumption that observed traits alone adequately capture variation in diversification rates. Here, a strikingly different dynamic emerged. Viviparity in cold environments is generally associated with elevated lineage turnover: origination is rapid, but persistence is comparatively short-lived (Fig. 2).

**Fig. 2.**
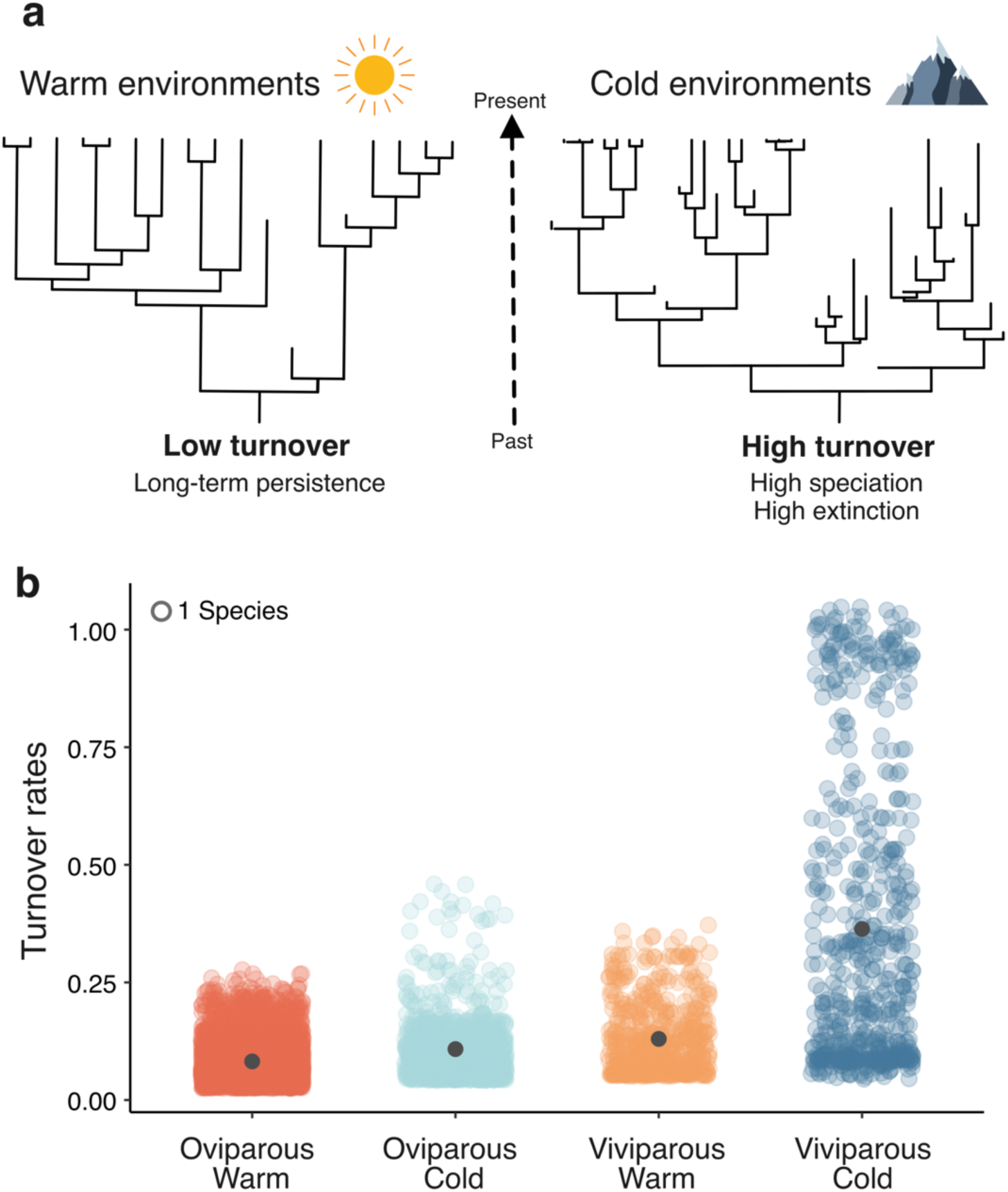
Contrasting macroevolutionary routes underlying the evolution of viviparity. (**A**) Conceptual schematic illustrating two distinct diversification trajectories of viviparous lineages. In cold environments, viviparity is associated with high lineage turnover, characterized by frequent speciation and extinction. In warm environments, viviparous lineages exhibit lower turnover but greater long-term persistence. (**B**) Rates of lineage turnover across reproductive mode-environment combinations. Viviparous lineages associated with cold environments exhibit the full gamut of turnover rate possibilities, but on average exhibit markedly higher turnover than viviparous lineages in warm environments and oviparous lineages, regardless of thermal environment. Dots represent model-averaged species-specific turnover rates, and black dots indicate the mean turnover rate for each group.

Diversification dynamics were also highly uneven among viviparous clades in cool environments, with hidden-rate models revealing substantial heterogeneity in turnover rates across lineages (Fig. 2, Table S3). Among cold-associated viviparous lineages, liolaemid lizards again rank among those with the highest turnover rates, together with Eurasian vipers (Fig. S6). These clades are strongly associated with montane and cool environments, reinforcing the view that mountain systems (and their associated climates and geological dynamism) promote both rapid lineage splitting and elevated extinction (*52–54*).

Despite this rate heterogeneity, viviparous lineages in cold environments nonetheless exhibit substantially higher turnover than those in warm environments (Fig. 2). Warmer environments, particularly at lower latitudes, have experienced greater climatic stability through time, with more limited temperature fluctuations across glacial-interglacial cycles (*39*). Climatic stability likely limits range fragmentation and demographic collapse, slowing the rate of both speciation and extinction relative to more climatically unstable cold regions. Yet the same instability that promotes speciation may also elevate extinction in cold regions. High turnover is indeed observed in many vertebrate lineages associated with temperate environments (*55*), and turnover rates also increase, albeit more modestly, in cold-associated oviparous squamates (Fig. 2). Cold-adapted viviparous lineages, however, appear particularly susceptible to this dynamic. They disproportionately occupy the coldest environments (*44*) and, because reversals to oviparity are rare, adaptation to changing climates must occur without the evolutionary option of reverting to oviparity (*56*).

Together, these results suggest that live birth follows two contrasting macroevolutionary trajectories – rapid but ephemeral bursts of radiation in cold environments, and slower but more durable persistence in warm ones. Environmental conditions therefore shift the balance between two alternative currencies of biodiversity accumulation: lineage production and lineage persistence. Although these trajectories differ fundamentally in how diversity is generated and maintained, both contribute to its long-term build-up.

### Biodiversity signatures of live birth

If the macroevolutionary dynamics of viviparity differ across environments, they should also leave distinct signatures in present-day diversity. To evaluate these legacies, we extracted 78 monophyletic families from the phylogeny of Title et al. (*3*) and categorized each according to the predominant reproductive mode and thermal environment of its species (Fig. 3, Fig. S7, Supplementary Text). Family age alone does not predict species richness (P = 0.44, slope = 0.001, R^2^ = 0.007, Fig. S8), indicating that present-day diversity is not simply a consequence of time. Families dominated by a single reproductive mode and thermal environment tend to be rarer and species-poor, particularly those largely composed of viviparous species (Fig. 3a, Fig. S7). The rarity of cold-associated viviparous families is consistent with rapid lineage origination being offset by high extinction. Warm-associated viviparous clades are comparatively more common because they persist longer despite slower accumulation. The most species-rich families, however, are more likely to span multiple reproductive modes, thermal environments, or both (i.e., generalists and thermal generalists, Fig. 3a), suggesting a potential association between evolutionary flexibility and species richness. As reversals from viviparity to oviparity are rare in squamates (*28*, *30*, *31*) (Fig. 1, Fig. S1-2, Supplementary Text), the ability of viviparous lineages to occupy a broad range of thermal conditions – potentially through physiological, behavioral buffering, ecological versatility, or some combination thereof – may contribute to their persistence across environmental changes and, consequently, to species accumulation over time. Patterns among oviparous clades point in the same direction, as thermally generalist oviparous families tend to be substantially richer and more common than cold-associated oviparous clades. These patterns are consistent with the hypothesis that the capacity to occupy different thermal environments may contribute to species richness, regardless of reproductive mode. Rather than suggesting that specialization within any single reproductive or thermal regime is the primary route to diversity, our findings highlight the potential importance of evolutionary flexibility in shaping species richness. In this way, evolutionary flexibility may enhance species richness not only by accelerating diversification (*57*) but also by allowing lineages to exploit alternative routes to diversity, a possibility that warrants further investigation.

**Fig. 3.**
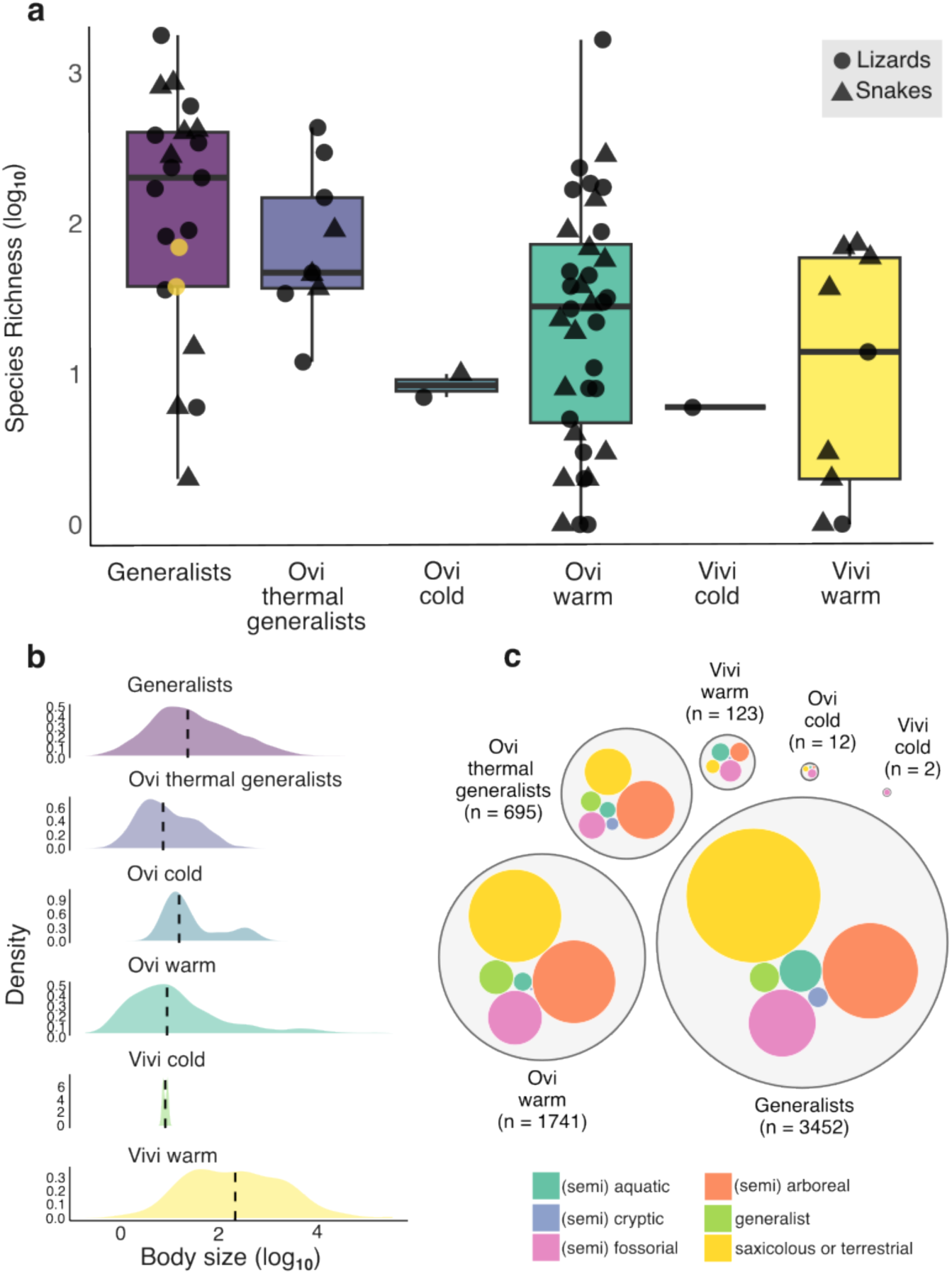
Distinct macroevolutionary routes of viviparity leave contrasting signatures in present-day squamate diversity. (**A**) Species richness of squamate families categorized by the predominant reproductive mode and thermal environment of their constituent species. Circles denote lizard families and triangles denote snake families. Families dominated by viviparous species and associated with a single thermal environment are generally rare and species-poor. (**B**) Density distributions of body size (log_10_) for species belonging to families categorized by reproductive mode and thermal environment. Families dominated by viviparous species in warm environments tend to comprise larger-bodied species. (**C**) Proportional use of major microhabitats among species in each family category. Outer circle areas are proportional to the total number of species in each category, as indicated by n. Within each outer circle, colors identify microhabitats, and the area of each inner circle represents the proportion of species in that family category that use the corresponding microhabitat. In the “Vivi warm” category, the proportion of terrestrial species is lower compared to fossorial and aquatic species. Categories are defined as follows: “Vivi Cold” - families with predominantly viviparous species in cold environments; “Vivi warm” - families with predominantly viviparous species in warm environments; “Ovi cold” - families with predominantly oviparous species in cold environments; “Ovi warm” - families with predominantly oviparous species in warm environments; “Ovi thermal generalists” - families with predominantly oviparous species but spanning both thermal environments; “Generalists” - families not dominated by a single parity-environment combination (but including two families composed predominantly of viviparous species, with species in either cold or warm environments; yellow circles).

The evolution of viviparity in warm and cold environments is also associated with different ecological and morphological configurations (Fig. 3). In warm environments, families dominated by viviparous species either evolved exceptionally large bodies (such as boas and anacondas) or moved away from terrestriality (namely aquatic or fossorial specialists; such as file and shield-tailed snakes) (Fig. 3). Larger body size and reduced surface activity likely mitigate some of the locomotor, predation, and energetic costs associated with pregnancy (*23*, *26*, *58*) while also reducing juvenile mortality, consistent with patterns reported in other viviparous vertebrates (*43*). These advantages may contribute to the long-term persistence of viviparous clades in warm environments. In cold environments, the only family primarily composed of viviparous species (Anniellidae) contains just two species in our dataset, both fossorial sand-dwellers (Fig. 3). The only two oviparous families from cold environments also comprise a larger proportion of fossorial species (although this pattern is based on a sample of only 12 species), suggesting that fossoriality may represent an ecological strategy that also facilitates persistence in cold climates, irrespective of reproductive mode.

Viviparity also imposes physiological challenges that differ across thermal environments, and lizards and snakes appear to navigate these challenges in fundamentally different ways.

Lizards inhabiting cold environments maintain lower body temperatures, especially when viviparous (Fig. 4a), consistent with the tendency of viviparous species to occupy colder micro- and macrohabitats (*20*, *44*, *59*). Body temperature increases with body size only among viviparous lizards from cold environments (Fig. 4a), a pattern that may reflect selection for maintaining body temperatures favorable for embryogenesis (*58*). Among alethinophidian snakes (all snakes, except for blind snakes), which encompass nearly all origins of viviparity in snakes and all species represented in our physiological dataset, body temperature is unrelated to reproductive mode, thermal environment, or body size (Fig. 4a). Alethinophidian snakes generally exhibit lower body temperatures than lizards (mean of 23.5°C vs. 31°C, respectively; Fig. S9, see also (*60*)), along with longer periods of inactivity, infrequent feeding, and lower mass-specific metabolic demands (*61*). These traits suggest that snakes already occupy a relatively cool-adjusted regime (Figs. S9-10), potentially lowering the physiological threshold for the evolution and persistence of viviparity. This could be especially true in warm environments where most families dominated by viviparous species are primarily composed of snakes (Fig. 3). Consistent with this pattern, our reconstructions infer a shift toward lower body temperature near the origin of Alethinophidia, with only one subsequent shift within garter snakes, after the emergence of viviparity in this predominantly cold-adapted lineage (Fig. S11, Table S4, Supplementary Text). The universally elongated body plan of snakes may also contribute to this decoupling among reproductive mode, thermal environment, and body temperature by enhancing their capacity to maintain thermal differences among body regions (62). Such regional heterothermic behavior could partly uncouple the thermal requirements of viviparity from whole-body temperature and broader environmental conditions by allowing females to expose (or hide) only embryo-bearing regions of the body to solar radiation (Fig. 4b). As with diversification dynamics, ecology, and morphology, the physiological consequences of viviparity differ across thermal environments. However, physiological evolution also depends on where lineages phylogenetically begin because snakes and lizards approach viviparity from fundamentally different morphological, thermal, and metabolic starting points.

**Fig. 4.**
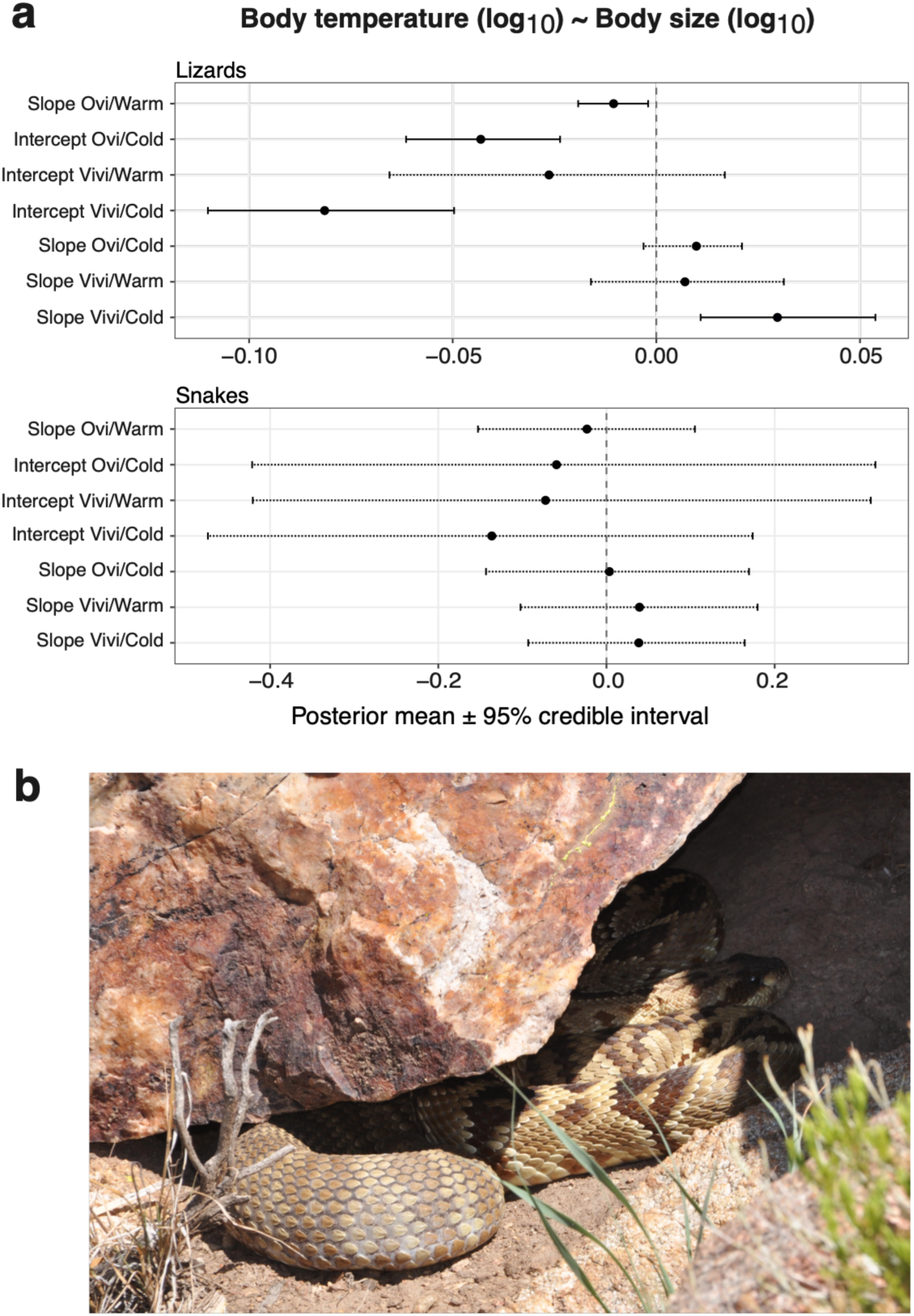
Physiological responses to viviparity vary across thermal environments and lineages. (**A**) Mean body temperature is modeled as a function of body size (log₁₀ maximum body mass), reproductive mode, thermal environment, and their interactions. Estimates are shown relative to oviparous species in warm environments (reference category). In lizards (n = 949 species), body temperature increases with body size only in viviparous species from cold environments. In snakes (n = 107), body temperature shows no clear association with reproductive mode, thermal environment, or body size. Points indicate posterior means, and bars represent 95% credible intervals from phylogenetic mixed-effects models fitted separately for lizards and snakes. Species counts (lizards/snakes) were 520/14 (oviparous-warm), 239/15 (oviparous-cold), 48/20 (viviparous-warm), and 142/58 (viviparous-cold). Body temperature data were compiled from 69 Solid bars denote effects with credible intervals not overlapping zero. (**B**) Regional heterothermy in a pregnant rattlesnake (*Crotalus molossus*). The female remains largely sheltered within a cool-rock crevice while exposing the posterior region of the body, where developing embryos are located, to direct solar radiation. Photograph by Jeffrey J. Smith, Advocates for Snake Preservation, and used with permission.

### Conclusions

The repeated evolution of live birth reveals that the consequences of a trait widely regarded as a key innovation depend on the environmental conditions in which it originates. While viviparity disproportionately originates in cold environments, cold climate lineages are subject to rapid turnover. Origins of live birth in warm environments are less common, but once evolved, tend to persist for much longer evolutionary time periods. Both settings generate diversity, but via different routes. These trajectories are associated with distinct ecological, morphological, and physiological configurations.

As context-dependence is increasingly recognized as pervasive in the study of key innovations (*13*, *14*), disentangling its role in shaping macroevolutionary dynamics is a major empirical and methodological challenge. Here we address this challenge by integrating multiple comparative approaches to uncover the macroevolutionary consequences of live birth. Because the repeated origins of a phenotype unfold within their own web of environmental, ecological, physiological, and historical contingencies, phenotypes traditionally considered key innovations are therefore better studied not as standalone drivers of diversification, but rather as components of evolutionary systems that jointly shape biodiversity through time (*13*, *64*). Progress in understanding key innovations will depend less on identifying universally advantageous traits than on understanding how the conditions surrounding each origin shape its evolutionary fate.

## Acknowledgments

We thank members of the Muñoz lab for valuable discussions and feedback throughout the development of this study. We acknowledge the Yale Center for Research Computing for providing access to the Bouchet high-performance computing cluster used in this study. We also thank Tiago B. Quental for providing computational resources that supported part of the statistical analyses.

## Author contributions

Conceptualization: LRVA, MMM, and GB, with input from SDG and JCU.

Methodological design: LRVA, MMM, and GB, with input from SDG and JCU.

Data compilation and curation: LRVA and SFDG.

Statistical Analyses: LRVA, GB, FAM, LJR.

Interpretation: LRVA, GB, MMM, with input from HWG, FAM, and JCU. Writing – original draft: LRVA.

Writing – review & editing: LRVA, MMM, FAM, SFDG, HWG, GB, LJR, and JCU.

## Data, code, and materials availability

All code and datasets used in this study can be found publicly available through Dryad at TBD (*65*).

## Supplementary Materials

Materials and Methods Supplementary Text Figs. S1 to S11 Tables S1 to S4 References (*66–110*)

