## SupplementaryMaterial for "The evolutionary fate of live birth depends on where it begins"

Corresponding author: laura.alencar@yale.edu


**The PDF file includes:**

Materials and Methods
Supplementary Text
Figs. S1 to S11
Tables S1 to S4

### Materials and Methods

#### Reproduction mode and environmental temperature

We used the global dataset of Zimin et al. (*44*), which compiled reproductive-mode and environmental data for 9,061 species of non-marine squamates, more than 76% of all described squamate species (*34*). In this dataset, species are classified as oviparous, viviparous, or mixed. Whereas oviparous females lay eggs, viviparous females exhibit complete intrauterine embryonic development followed by parturition, regardless of the mode of fetal nutrition (e.g., via a placenta or yolk) (*33*) (see Supplementary Text). Two species, *Sceloporus minor* and *S. bicanthalis*, are listed as oviparous and mixed, respectively; however, field and laboratory observations confirm both as viviparous (*66*, *67*), and we updated their states accordingly. To ensure reliable inference in transition-based analyses, we excluded 17 species reported to have mixed reproductive modes (i.e., containing both viviparous and oviparous populations), as their small number would not provide sufficient statistical power (see Supplementary Text for extended discussion). Our analyses rely primarily on observed reproductive modes, with limited imputation used only to maintain broad phylogenetic coverage (see Supplementary Text). Environmental temperatures were taken from Zimin et al. (*44*), who calculated the mean annual temperature across each species range by averaging values across grid cells using species distribution maps from the Global Assessment of Reptile Distributions (*68*) and CHELSA v2.1 climate layers (years 1981-2010, 30 arc-sec resolution) (*69*). In analyses treating temperature as a discrete trait, we classified species as inhabiting cold or warm environments using a threshold of 18.7°C, corresponding to the upper bound of the coolest quartile of mean annual temperatures across all squamates in the dataset.

#### Phylogeny

We used the time-calibrated molecular phylogeny of Title et al. (*3*), which includes 6,885 species of squamate reptiles with available genetic data. This phylogeny was built by first generating a genomic backbone tree for 1,018 species, sequencing an average of 4.4 Mb across 4,945 loci per taxon. Title et al. (*3*) then used this backbone as a scaffold to incorporate thousands of additional taxa from GenBank, producing a dated species-level tree covering ~58% of all described squamates. Divergence times were estimated through a two-step calibration procedure in which a 134-taxon phylogenomic subsample was calibrated using 31 fossil constraints, and the resulting node ages were applied as secondary calibrations for the full tree. To ensure consistency between reproductive and environmental datasets and the phylogeny, we standardized species names, checked for synonyms, and identified potential typographical mismatches using the R packages *stringdist* (*70*) and *taxize* (*71*). We then pruned the tree to retain only species with complete data on reproductive mode and environmental temperature. After this curation, our final dataset contained 6,305 species of lizards and snakes with aligned phylogenetic and trait information.

#### Character Evolution Models

To evaluate how thermal environments influence the evolution of viviparity in squamates, we fitted a series of discrete character evolution models using the R package *corHMM* v2.8 (*46*, *72*). We compared five alternative models that differed in two key features: (1) whether transitions to viviparity (and reversals to oviparity) were independent of, or conditioned on, the thermal environments (cold versus warm) (*73*), and (2) whether gains and losses of viviparity and transitions between cold and warm environments occurred at equal or distinct rates. Full model descriptions are provided in the Supplementary Text. We expanded the best-supported model by adding hidden states and comparing models of increasing complexity using AICc, retaining additional states only when they improved model fit ($\Delta$AICc > 2). In this context, hidden states represent latent factors (e.g., environmental, ecological, genetic, or historical) not captured by warm-cold environments or reproductive mode categorization. These models allow lineages that share the same observed state (e.g., viviparous species in cold regions) to evolve under different underlying processes, revealing unmeasured factors that may shape transitions between reproductive strategies or thermal environments.

We also developed a new approach to assess how environmental temperature, treated as a continuous variable, influences transitions between reproductive modes (*45*). This new method is implemented as the function *fitcontMk* in the R package *phytools* v2.5 (*74*, *75*) and uses the discrete diffusion approximation of Boucher and Demery(*76*) to jointly model the evolution of a binary trait (reproductive mode) and a continuous trait (temperature). In this framework, transition rates between oviparity and viviparity can vary as a function of the state of the continuous trait, allowing us to test for temperature-dependent shifts in reproductive strategy. We compared this model to a null scenario in which reproductive mode evolves under a standard asymmetric Mk process and temperature evolves under Brownian motion, with no interdependence. Log-likelihoods of the separate null models were summed and compared with the joint *fitcontMk* likelihood to evaluate support for temperature-dependent transitions. The full description of the method can be found in Revell et al. (*45*)

Using the best-supported hidden-state model, we simulated 1,000 stochastic character maps (*77*), each representing an alternative but equally plausible evolutionary history of reproductive mode and thermal environment across squamates. In these simulations, we generated the evolutionary history of the combined traits using the transition rates estimated for each combination of mapped and hidden state. Then, for each map, we collapsed the hidden states so that only the observed reproductive-mode and thermal-environment states remained. We then used the function *describe.simmap* in the *phytools* R package to summarize the 1,000 maps, extracting the posterior probability of each state at every internal node. For each extant species, we identified the nearest ancestral node whose most probable state differed from the state observed at the tip and recorded the age of that node (Supplementary Text). This approach allowed us to determine the reproductive mode and environmental context from which each extant lineage arose, and the approximate timing of those.

#### Macroevolutionary Dynamics

To investigate whether viviparous lineages in cold regions are associated with faster diversification rates, we used two complementary approaches. In the first approach, we focused on the most recent parts of the phylogeny by comparing tip-specific rates of diversification across all species (following (*1*, *3*)). We used the tip rates estimated by Title et al. (*3*) using a *DR*-like statistic (*1*, *48*) and by using *ClaDS* (*49*). These metrics capture the tempo of evolution near the tips of the tree, placing greater weight on recent evolutionary history, while downweighing deeper evolutionary events (*1*, *3*, *78*). *ClaDS* uses a Bayesian framework in which speciation rates evolve across the phylogeny, and after a speciation event, rates in each descendant lineage are drawn from a lognormal distribution (*3*, *49*, *79*). Using phylogenetic generalized least squares (PGLS), we then tested for any association between reproductive mode (independent variable) and tip rates of diversification (dependent variables) using the R package *phylolm* v2.6.5 (*80*).

In the second approach, we used the Multistate Hidden-State Speciation and Extinction models (*MuHiSSE* (*50*)), implemented in the R package *hisse* v2.1.11 (*81*), to estimate diversification dynamics at deeper phylogenetic scales across lineages with different combinations of reproductive mode and thermal environment. We used a global sampling probability and fixed the root state as oviparous and warm (*82*, *83*). We compared five transition-rate models analogous to those used in our *corHMM* analyses (see above and Supplementary Text), but now adding turnover and extinction-fraction parameters that were allowed to vary among the four observed states (viviparous/cold, viviparous/warm, oviparous/cold, oviparous/warm). As in the *corHMM* analyses, once we identified the best-supported observed-state model, we expanded it to include one or more hidden states, adding additional unobserved evolutionary regimes until AICc values no longer improved ($\Delta$AICc > 2). In *MuHiSSE*, hidden states represent unobserved sources of diversification rate heterogeneity that are not explained by the observed character states. These hidden regimes allow lineages with the same observed reproductive mode and thermal environment to diversify under different underlying macroevolutionary processes. For example, two viviparous lineages in cold environments may show similar observed states yet exhibit markedly different turnover rates because of unmeasured factors. We reconstructed marginal ancestral states under the best-supported model using *MarginReconMuHiSSE* (*50*) and visualized turnover rates using *m_process_recon* and *m_scatterplot* in the R package *gghisse* v0.1.1 (*84*).

#### Assessing Clade-Wise Legacies of Viviparity

To assess how the macroevolutionary history of viviparity is reflected in present-day clade-level diversity, we identified monophyletic squamate families using the phylogeny of Title et al. (*3*) and the R package *MonoPhy* v1.3.1 (*85*). For families inferred as non-monophyletic, we evaluated and adjusted the placement of outlier and intruding taxa following *MonoPhy* diagnostics, increasing the number of monophyletic families retained in the analysis (see Supplementary Text). This procedure resulted in a final dataset of 78 monophyletic families. We classified each family according to the predominant reproductive mode and thermal environment of its constituent species. Families were assigned to one of six categories: (1) predominantly viviparous in cold environments (Vivi Cold), (2) predominantly viviparous in warm environments (Vivi warm), (3) predominantly oviparous in cold environments (Ovi cold), (4) predominantly oviparous in warm environments (Ovi warm), (5) predominantly oviparous but spanning both thermal environments (Ovi thermal generalists), and (6) a generalist category comprising families not dominated by a single parity-environment combination (but including two families composed largely of viviparous species occurring across both thermal regimes, see Supplementary Text).

To quantify how these parity mode-environment combinations relate to species accumulation, we compared total species richness among family categories using species counts from the Reptile Database in May 2025 (*34*). To assess whether clade-level legacies of viviparity extend to morphology and ecology, we compared maximum body size and microhabitat use of species (*44*, *63*, *86*) across family categories. Specifically, we used density distributions of species’ maximum body mass to evaluate differences in body-size distributions among categories, and we quantified the proportion of species occupying major microhabitat types to test whether microhabitat use differs among families associated with distinct reproductive modes and thermal environments (see Supplementary Text).

#### Quantifying the Physiological Signatures of Viviparity

The environmental context in which viviparity evolves may also leave a physiological imprint on viviparous lineages. To test how body temperature varies with body size, reproductive mode, and thermal environment, we fitted phylogenetic mixed-effects models separately for lizards and snakes using the R package *MCMCglmm* v2.36 (*87*). Mean body temperature was gathered from (*63*) and modeled as a function of maximum body mass, reproductive mode, thermal environment, and their interactions. Residual phylogenetic covariance was accounted for by including species identity as a random effect structured by the inverse phylogenetic relatedness matrix derived from the pruned phylogeny (i.e., Brownian motion). Models assumed Gaussian errors and were run for 5,000,000 MCMC iterations, sampling every 2,500 iterations, with the first 2,500,000 iterations discarded as burn-in. We assessed MCMC convergence by examining autocorrelation and effective sample sizes for all fixed-effect parameters. Autocorrelation was low and effective sample sizes were sufficiently large (>200) for all parameters, indicating adequate mixing and convergence of the chains.

We also used the R package *bayou* v2.3.2 (*88*, *89*) to identify macroevolutionary shifts in body temperature optima across squamates. *Bayou* fits multi-optima Ornstein-Uhlenbeck models using a Bayesian reversible-jump MCMC algorithm, allowing both the number and placement of optima shifts to vary across the phylogeny. We ran the MCMC chain for 77 million generations, sampling every 1,000 generations, and discarded the first 30% as burn-in. We retained shifts with posterior probability >0.5 that encompassed regimes with more than five species and represented changes in magnitude >1 °C (see Supplementary Text). We also used the R package *OUwie* v2.1 (*90*) to test whether the macroevolutionary adaptive optima for body temperature differ among thermal-reproductive mode combinations in lizards and snakes. We fitted alternative Ornstein-Uhlenbeck models across 10 stochastic character maps and selected the best-supported model using $\Delta$AICc >2 (see Supplementary Text).

### Supplementary Text

#### Reproductive mode data and inference

We categorized reproductive mode for squamate species using the dataset of Zimin et al. (*44*), which compiles reproductive and environmental information for 9,061 non-marine squamate species (>76% of described diversity(*34*)). For >79% species in their dataset, reproductive mode was assigned directly from published biological observations. For the remaining species, Zimin et al. (*44*) inferred reproductive mode using a set of ecological and phylogenetic criteria. These inferred cases represent less than 18% of the species included in our analyses. Thus, the dataset primarily reflects empirically documented reproductive biology while incorporating a limited proportion of inferred states to improve taxonomic coverage. Large-scale trait compilations are essential for macroevolutionary studies, but they also depend on continued natural-history research to refine trait assignments and evaluate imputed classifications. Our analyses, therefore, rely predominantly on observed reproductive modes while retaining broad phylogenetic representation.

In our analyses, we model reproductive mode as a binary trait (viviparous or oviparous). Viviparity is defined here as the retention of embryos within the oviduct until parturition, resulting in the birth of fully developed young (*33*, *44*). However, reproductive biology in squamates spans a continuum of developmental and anatomical variation. Degrees of placental complexity, maternal-embryonic nutrient exchange (from lecithotrophic to matrotrophic), eggshell reduction, and embryonic retention vary substantially among viviparous lineages, and even within species in some cases (*33*, *91*). Moreover, detailed developmental and anatomical data remain unavailable for the vast majority of viviparous squamates. Although a finer-scale classification capturing this continuum is desirable, current comparative datasets do not yet permit such resolution at a global scale. We therefore adopt a binary categorization to enable macroevolutionary inference across thousands of squamate species.

#### Bimodal reproductive modes and reversals to oviparity

An additional layer of complexity in squamate reproductive biology is the presence of within-species variation. In a small number of species (17 species in Zimin et al.’s dataset), populations are known to differ in reproductive mode, with oviparous and viviparous populations co-occurring within a single taxon. In several of these cases, reproductive mode variation has been associated with environmental gradients, particularly temperature (*92*), and many of these species span broad elevational ranges from lowlands to above 2,000 m. Of these 17 species, only one is a snake (*Helicops angulatus*) (see also (*93*)), and the remainder are lizards, predominantly skinks. The only lacertid reported to exhibit mixed reproductive mode is the common lizard, *Zootoca vivipara*, a model system for studying the genomic and developmental basis of reproductive transitions (*32*, *94*). Although it would be possible to define a third discrete category (“mixed”) in addition to “oviparous” and “viviparous”, for use in our trait evolution and trait-dependent diversification analyses, the small number of species exhibiting this condition would provide insufficient statistical power for reliable inference. Therefore, we excluded these species with bimodal reproductive modes from the dataset used in our analyses.

Reproductively bimodal species can provide important insights into evolutionary transitions in reproductive mode because they may represent transitional stages along the continuum between oviparity and viviparity (*32*, *91*, *95*). For example, the Australian skink *Saiphos equalis* includes oviparous individuals that exhibit reproductive traits atypical of most oviparous squamates, producing eggs with only partially calcified shells (*96*, *97*). However, the position of reproductively bimodal taxa along the continuum between oviparity and viviparity remains unclear. While many of these taxa have closely related oviparous species, the reproductively bimodal snake *Helicops angulatus* occurs within a predominantly viviparous clade (*93*). These different phylogenetic contexts naturally raise the question of whether reversals between reproductive modes may occur.

Although our focus here is on the macroevolutionary dynamics associated with the origins of viviparity, the potential for reversals to oviparity across squamates provides additional evolutionary context for reproductive transitions. We found that viviparous lineages associated with cold environments tend to be phylogenetically young and exhibit high turnover rates. If reversals are possible, cold-adapted viviparous lineages could persist longer if they revert to oviparity as climates warm, providing an alternative to extinction or warm-adapted viviparity. Reversibility to oviparity may be more feasible early in the evolutionary history of viviparity, when fewer genetic changes have occurred (*94*, *97*, *98*) and may therefore be more likely in recently evolved, cold-adapted viviparous lineages than in older viviparous clades, where greater genomic divergence may limit reversibility (*99*).

While reversals to oviparity likely occur in some lineages, the ability to reverse would likely vary across squamates. Our trait evolution analyses recover some instances of reversals across squamates (Fig. 1, Fig. S1), although these occur at very low rates (Fig. S1-2), reflecting their rarity in our dataset. Our reconstructions recover mostly recent reversals, although a few are inferred to date back approximately 50 million years (Fig. S3). Oviparity has long been regarded as a trait subject to Dollo’s law of irreversibility (*30*, *100*), and although potential reversals have been reported (e.g., in sand boas (*101*), in liolaemid lizards (*102*), and in the common wall lizard (*94*)), the issue remains the subject of considerable debate (*20*, *31*, *103*, *104*).

#### Species categorization regarding environmental temperature

Environmental temperatures were taken directly from Zimin et al. (*44*), who calculated the mean annual temperature (BIO1) across each species range by averaging values across grid cells using species distribution maps from the Global Assessment of Reptile Distributions (GARD, http://www.gardinitiative.org (*68*, *105*)) and CHELSA v2.1 climate layers (years 1981-2010, 30 arc-sec resolution (*69*)). In the analyses where we treat temperature as a discrete binary trait, we classified species as inhabiting cold or warm environments using a threshold of 18.7 °C, corresponding to the upper bound of the coolest quartile of mean annual temperatures across all squamates in the dataset. Temperatures below this threshold were classified as ‘cold’ environments, and values above it as ‘warm’ environments.

In this study, we focus on the macroenvironmental thermal context to evaluate how the environments in which viviparous species diversify are associated with macroevolutionary consequences across squamates. This macro-scale perspective captures a key dimension of the environmental context shaping lineage diversification ((*53*, *106*, *107*) and many others). At the same time, however, oviparous and viviparous species may also differ in the microenvironmental temperatures they experience, even within similar macroenvironmental conditions (*108*). Although such microenvironmental variation is not explicitly incorporated in our analyses, it is unlikely to alter the macroevolutionary patterns identified here, which are defined at the scale of species’ geographic distributions. Instead, we interpret the microthermal environment of a species as a consequence of the macroenvironmental conditions in which a species occurs. For example, viviparous lineages in warm regions may frequently use locally cooler microhabitats that buffer embryos from potentially deleterious temperatures (*109*), thereby contributing to their persistence in these environments. Our combination of macroenvironmental temperature with field-measured body temperature allows for insight into this possibility. For example, colder body temperatures in snakes (Fig. S9) are likely associated with more secretive habits and the use of cooler microhabitats, which may further facilitate persistence and contribute to the predominance of viviparous snakes in warm macroenvironments. Finally, lizards in the family Anniellidae are classified here as occurring in cold macroenvironments and represent the only family in our dataset composed predominantly of viviparous species in colder regions (Fig. 3). However, these fossorial, sand-dwelling taxa likely experience relatively warmer and more stable microthermal conditions (*110*), illustrating how fine-scale thermal environments can mediate organismal exposure to broader climatic regimes (*108*). Taken together, the influence of microenvironmental temperatures is partly captured by traits such as microhabitat use (Fig. 3) and body temperature (Fig. 4, Fig. S9-11), both analyzed here, which may act as mechanisms facilitating the occurrence and persistence of viviparous species across contrasting thermal regimes.

#### Modeling the evolution of reproductive mode and environmental temperature as discrete traits

To evaluate how thermal environments influence the evolution of viviparity in squamates, we fitted a series of discrete character evolution models using the R package *CorHMM* (*46*, *72*). We compared five alternative models that differed in two key features: (1) whether transitions to viviparity (and reversals to oviparity) were independent of, or conditioned on, the thermal environments (cold or warm), and (2) whether gains and losses of viviparity and transitions between cold and warm environments occurred at equal or distinct rates:

**Model 1**: Transition rates between oviparous and viviparous lineages differ across cold and warm environments. This model evaluates whether the transition rate for viviparity originating in cold environments is higher than for viviparity originating in warm environments or for viviparous lineages transitioning from warm to cold environments. This is the most complex model in which all transition rate parameters are free to vary.

**Model 2**: The origin of viviparity is independent of environmental temperature, but transition rates from viviparity to oviparity differ between environments. In other words, Model 2 constrains the transitions between reproductive modes, assigning a single rate from oviparity to viviparity regardless of the thermal environment, but allows the opposite to happen with rates conditioned on the thermal environment. Transitions within reproductive modes and thermal environments are allowed to be different.

**Model 3**: Origins of viviparity and reversals back to oviparity are independent of environmental temperature. Transitions between warm and cold environments occur at different rates within viviparous and oviparous lineages.

**Model 4.** The origins of viviparity and reversals to oviparity are independent of environmental temperature but occur at different rates. Similarly, transitions between warm and cold environments are independent of reproductive mode.

**Model 5.** The origins of viviparity and reversals to oviparity are independent of environmental temperature and occur at equal rates. Similarly, transitions between warm and cold environments are independent of reproductive mode but occur at equal rates.

Below is a schematic representation of these five discrete-state models fitted and compared using *corHMM*. Arrows indicate allowed transitions among reproductive modes and thermal environments, and numbers denote whether transition rates are constrained to be equal or allowed to differ. Model 1 with 4 hidden states (i.e., 5 rate categories) was the best (Fig. S1, Table S1).

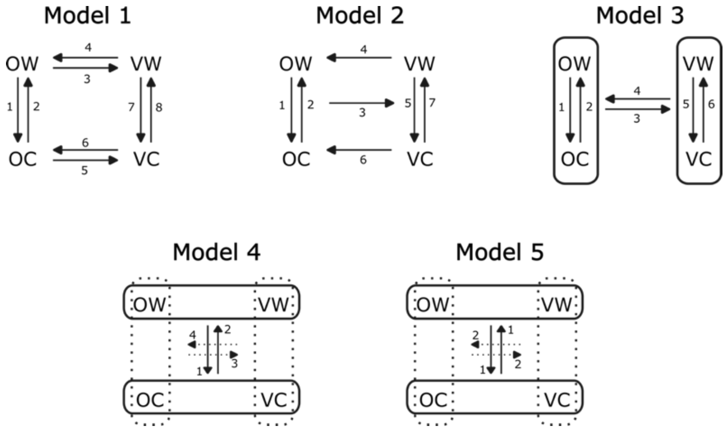


#### Modeling reproduction mode evolution as a function of continuous temperature

To assess how environmental temperature, now treated as a continuous variable, influences transitions between reproductive modes, we used a new method implemented as the function *fitcontMk* in the R package *phytools* (*74*, *75*), which uses the discrete diffusion approximation of Boucher & Demery (*45*, *76*). In this framework, transition rates between oviparity and viviparity can vary as a sigmoidal function of the continuous trait. We compared this model to a null scenario in which reproductive mode evolves under a standard asymmetric Mk process and temperature evolves under Brownian motion, with no interdependence. Log-likelihoods of the separate null models were summed and compared with the joint *fitcontMk* likelihood to evaluate support for temperature-dependent transitions. AICs were also estimated and compared.

Regardless of how environmental temperature is modelled, either as discrete categories (cold or warm) or as a continuous variable, our results converge on the same pattern: transitions to viviparity are more frequent at lower temperatures and rarer in warmer environments. However, the inflection point of the sigmoid curve obtained from the continuous diffusion approach occurs at substantially lower temperatures (~8 °C) than the threshold used to define cold versus warm environments (18.7 °C), indicating that the strongest temperature dependence of transitions is concentrated at even colder values. In the *corHMM* analyses, where temperature is treated as a discrete trait, this heterogeneity within cold environments is instead captured by hidden states, which allow transition rates to vary among lineages occupying similarly thermal regimes (e.g., compare states A and B in Fig. S1). In contrast, transitions to viviparity in warm environments remain consistently low across hidden states. Together, these complementary approaches indicate that the association between viviparity and cold environments is robust, while also revealing substantial variation in evolutionary dynamics within cold regimes (see also the heterogeneity in turnover rates for viviparous lineages in cold environments, Fig. S2 and Fig. S4).

#### Stochastic character mapping and estimated timing of state transitions

Using the best-supported hidden-state model from our *CorHMM* analyses (Model 1 + four hidden states) (Table S1), we simulated 1,000 stochastic character maps, each representing an alternative but equally plausible evolutionary history of reproductive mode and thermal environment across squamates. We simulated each map using the full transition matrix, treating each hidden category separately. Once simulated, we collapsed the hidden states into their corresponding mapped state (e.g., 00A, 00B, 00C, and 00D would be combined into 00), so that only the observed reproductive mode and thermal environment states were retained. We summarized the resulting maps using the *describe.simmap* function in the *phytools* R package, extracting the posterior probability of each state at every internal node.

For each extant species, we identified the nearest ancestral node whose most probable state differed from the state observed at the tip and recorded the age of that node. Below is a sample of the information that we summarized by combining the 1,000 stochastic character maps generated under the best-supported *CorHMM* model. State combinations are coded as 0|0 = oviparous in warm environments, 0|1 = oviparous in cold environments, 1|0 = viviparous in warm environments, and 1|1 = viviparous in cold environments. Node ages are in millions of years.

| Tip | Tip State | Ancestral State | Node Age |
| --- | --- | --- | --- |
| *Conopsis lineata* | 1 \| 1 | 1 \| 0 | 3.775 |
| *Sonora semiannulata* | 0 \| 1 | 0 \| 0 | 6.17 |
| *Sonora aemula* | 0 \| 0 | 0 \| 0 | 213.192 |
| *Tantilla gracilis* | 0 \| 1 | 0 \| 0 | 2.751 |

| | | | |
|---|---|---|---|
| ... | … | … | … |

This approach allowed us to determine the reproductive mode and environmental context from which each extant lineage likely arose, and the approximate timing of those (Fig. S3). This approach captures the timing of the last inferred shift but does not explicitly account for transitions that may have occurred along branches. As a result, some inferred node ages may postdate the true timing of evolutionary change. This limitation is illustrated by the panels shaded in grey in Fig. S3, which correspond to apparent double transitions (e.g., oviparous warm → viviparous cold). Because the models do not allow simultaneous changes in both reproductive mode and thermal regime, these panels do not represent single evolutionary events but rather sequences of changes occurring along branches. Consequently, older node ages in these panels should not be interpreted as the timing of a single transition. Importantly, our central comparison between viviparity origins in warm environments (oviparous warm → viviparous warm) and viviparity origins in cold environments (oviparous cold → viviparous cold) is less sensitive to sequences of transitions along a lineage because it does not require multiple evolutionary steps. Therefore, the contrast in timing remains informative for comparing the relative ages of viviparity origins across thermal environments.

#### Monophyletic families

To assess how the macroevolutionary history of viviparity is reflected in present-day clade-level diversity, we identified monophyletic squamate families using the phylogeny of Title et al. (*3*), the R package *MonoPhy* (*85*), and the classification in Zimin et al. (*44*). For the families inferred as non-monophyletic by *MonoPhy*, we evaluated and adjusted, when appropriate, the placement of outlier and intruding taxa following *MonoPhy* diagnostics and the Reptile Database (*34*) (see below). This procedure resulted in a final dataset of 78 monophyletic families.

| Family | Modifications made |
|---|---|
| Colubridae | Placed *Enuliophis sclateri* as Colubridae. It was previously as Dipsadidae in the dataset. |
| Natricidae | Placed *Rhabdops olivaceus* as Natricidae. It was previously as Colubridae in the dataset. |
| Dipsadidae | Placed *Stichophanes ningshaanensis* as Dipsadidae. It was previously as Colubridae in the dataset. |
| Lamprophiidae | Placed *Micrelaps muelleri* and *Micrelaps bicoloratus* in their own family Micrelapidae; *Buhoma depressiceps* and *Buhoma procterae* were placed in "Incertae Sedis". All these four species were previously as Lamprophiidae in the dataset. |
| Pseudaspididae | *Psammodynastes pulverulentus* and *Psammodynastes pictus* were previously assigned in this family and we now placed them as Psammodynastidae. |
| Cylindrophiidae | |

| | |
|---|---|
| | We included the single Anomochilidae species in our dataset within Cylindrophiidae to maintain monophyly. Hereafter, we refer to this group as 'Cylindrophiidae'. |

#### Family-level classification of reproductive mode and thermal environment

We classified each family according to the predominant reproductive mode and thermal environment of its constituent species. Families were assigned to one of six categories based on the distribution of parity mode and thermal environment among species in our dataset. Specifically, families were classified as: (1) predominantly viviparous in cold environments, if >80% of species were viviparous and associated with cold temperatures; (2) predominantly viviparous in warm environments, if >80% of species were viviparous and associated with warm temperatures; (3) predominantly oviparous in cold environments, if >80% of species were oviparous and associated with cold temperatures; (4) predominantly oviparous in warm environments, if >80% of species were oviparous and associated with warm temperatures; (5) predominantly oviparous spanning both thermal environments, if > 80% of species were oviparous but not concentrated in either thermal regime; and (6) a generalist category comprising families not dominated by a single parity-environment combination, but including two lizard families (Cordylidae and Xantusiidae) composed largely of viviparous species occurring across both thermal regimes.

#### Microhabitat categorization of squamate species

We adopted the microhabitat categorization scheme developed by Meiri **(*86*)** with minor modifications. Species were assigned to one of six microhabitat categories based on their reported habitat use: (1) fossorial or semi-fossorial, including species classified as fossorial or fossorial in combination with another habit (e.g., fossorial and terrestrial); (2) arboreal or semi-arboreal, including species classified as arboreal or arboreal in combination with another habit (e.g., arboreal and terrestrial); (3) cryptic or semi-cryptic, including species classified as cryptic or cryptic in combination with another habit (e.g., cryptic and terrestrial); (4) aquatic or semi-aquatic; (5) saxicolous or terrestrial, including species classified as saxicolous, terrestrial, or both; and (6) generalist, comprising species reported to use more than two distinct microhabitats (e.g., saxicolous, fossorial, and terrestrial). *Amblyrhynchus cristatus* (marine iguana) was classified as terrestrial because the aquatic or semi-aquatic category was restricted to species using freshwater habitats. Fully marine taxa (e.g., sea snakes) are not included in Zimin et al. **(*44*)** and, therefore, are not included in our dataset.

#### Physiological signatures of viviparity

In addition to the mixed-model analyses presented in the main text using *MCMCglmm*, we used the R package *bayou* (v 2.2.0 (*88*, *89*)) to identify shifts in body temperature optima across squamates. Bayou fits multi-optima Ornstein-Uhlenbeck models using a Bayesian reversible-jump MCMC algorithm, allowing both the number and placement of adaptive shifts to vary across the phylogeny. We used the mean and standard deviation of empirical body temperature across squamates as starting values for theta (phenotypic optima) and set the prior for the maximum number of shifts as half of the number of branch lengths in the phylogeny. We ran MCMC chains for 77 million generations, sampling every 1000 generations. We discarded the first 30% of generations as burn-in and assessed convergence by checking the tracer plot of the parameters and effective sample sizes (>100). To focus on biologically meaningful shifts, we considered only shifts (or macroevolutionary regimes) with > 1°C of magnitude change compared to their immediate ancestral body temperature regime, with posterior probability > 50%, and characterizing regimes with more than five species. Phylogenies were pruned to match the body temperature dataset, and body temperature values were $\log_{10}$ transformed before analysis.

The results from *bayou* mirror those from *MCMCglmm*. In lizards, *bayou* recovers multiple shifts toward lower body temperatures in viviparous lineages, particularly those associated with cold environments (Fig. S11). For example, these include shifts within the cold-adapted New Zealand skinks (*Oligosoma*, shift 16 in Fig. S11 and Table S4), and the Andean genera *Phymaturus* (shift 5 in Fig. S11 and Table S4) and *Liolaemus* (shifts 6 and 7 in Fig. S11 and Table S4). Although snakes exhibit lower body temperatures than lizards (Fig. S9), this difference appears to originate early in snake evolution, with a shift toward lower thermal optima at the origin of the Alethinophidian snakes (shift 1 in Fig. S11 and Table S4). Despite more limited physiological data for snakes, and these data largely biased toward viviparous species (78 viviparous versus 29 oviparous species), their overall thermal biology is consistent with a slower life-history pace relative to lizards(*61*). Additional data are therefore unlikely to overturn the general pattern of lower body temperatures in snakes. Snakes also show less evidence of repeated shifts toward lower body temperatures after their initial divergence, although this should be tempered by the more limited physiological data available for the group. Notably, the only other shift detected after snakes started to diversify occurs within an already viviparous and cold-adapted clade, the garter snakes (*Thamnophis*, shift 2 in Fig. S11 and Table S4). These patterns suggest a partial decoupling among reproductive mode, thermal environment, and body temperature in snakes. In snakes, the evolution of viviparity largely occurred within an already low-temperature physiological regime, whereas in lizards, shifts toward lower body temperatures are more tightly associated with the repeated emergence of viviparity in cold environments.

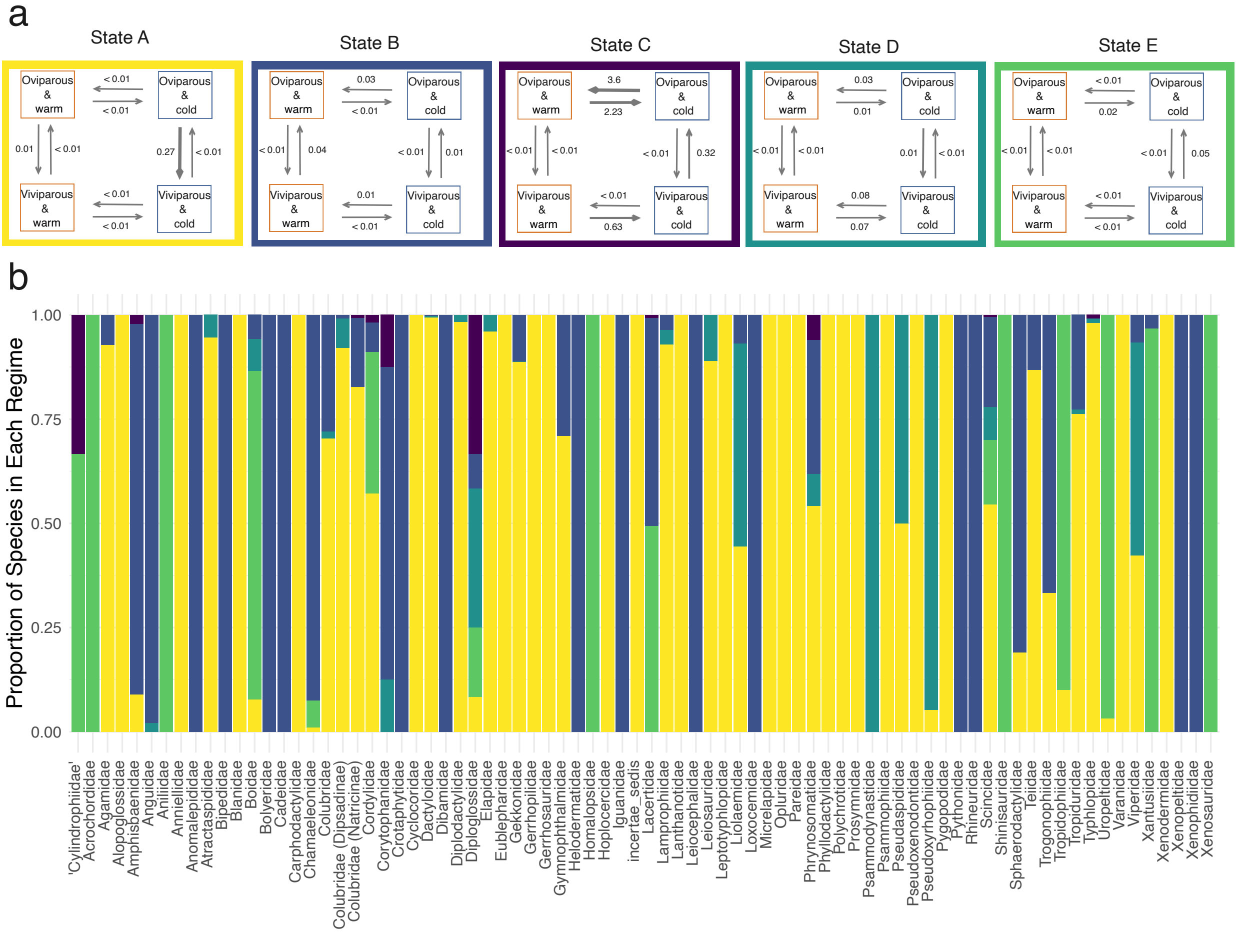


**Fig. S1. Evolutionary routes linking reproductive mode and thermal environment in squamates.** (a) Schematic representation of the five inferred evolutionary routes (States A-E) describing transitions among reproductive mode (oviparous vs viviparous) and thermal environment (warm vs cold). Arrows indicate the direction of transitions, and values denote the frequency of transitions between states (see Methods). State A represents the dominant pathway, characterized by frequent origins of viviparity in cold environments and, to a lesser extent, in warm environments. In contrast, states B-E capture alternative, less common combinations of reproductive mode and thermal context transitions. (b) Proportional representation of squamate species within each pathway (States A-E) across families, highlighting substantial heterogeneity among clades in the evolutionary routes associated with viviparity. Cylindrophiidae is referred to as ‘Cylindrophiidae’ for taxonomic adjustments. See Supplementary Text for details.

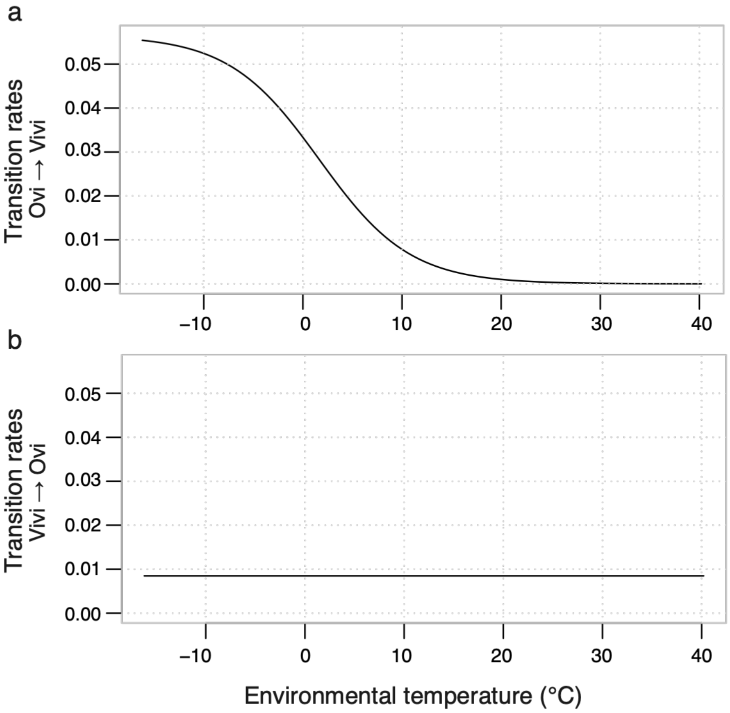


**Fig. S2. Phylogenetic approaches treating temperature as continuous show the same dominant pattern: transitions to viviparity become increasingly likely at lower temperatures (a), whereas reversions to oviparity are rare across all thermal environments (b)**. Support for temperature-dependent transitions was assessed by comparing a joint *fitcontMk* model with a null model assuming independent evolution of reproductive mode (asymmetric Mk) and temperature (Brownian motion). The joint model better fit the data (logLik = −18297.33, AIC = 36612.65) than the independent models (logLik = −20846.19, AIC = 41700.38).

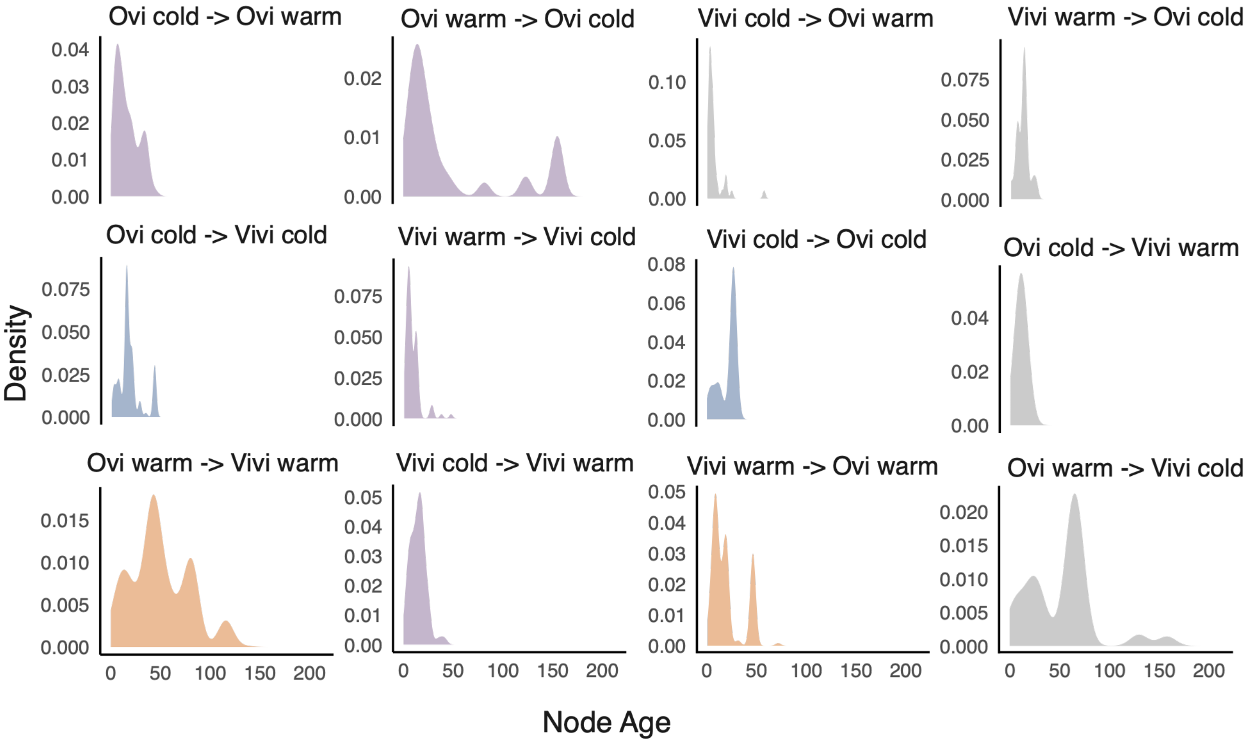


**Fig. S3. Summarizing stochastic character reconstructions shows that the origins of viviparity in cold environments (ovi cold → vivi cold) are substantially younger than those in warm environments (ovi warm → vivi warm).** Transitions of viviparous lineages between warm and cold environments, as well as reversions to oviparity, are also comparatively recent events (see Supplementary Text for details). Node age is in millions of years.

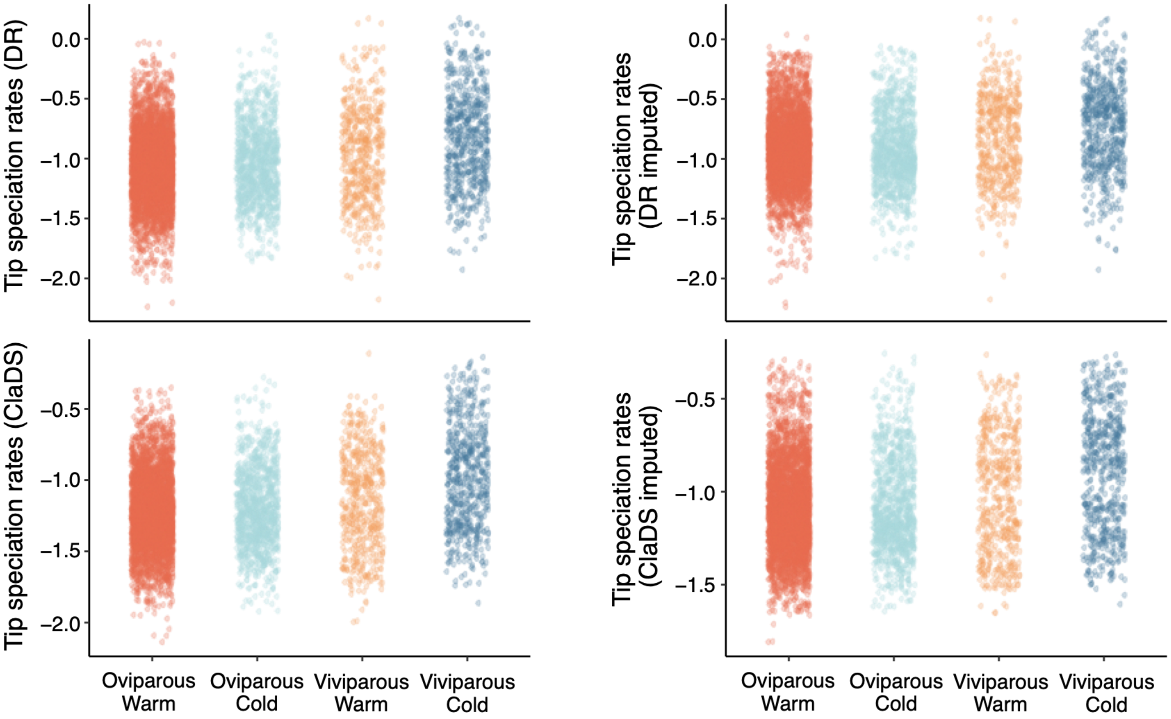


**Fig. S4. Distributions of tip speciation rates (*DR* and *ClaDs* metrics) across reproductive modes and thermal contexts**. Distributions of rates show extensive overlap among states, indicating limited differentiation in recent diversification rates. Title et al. (*3*) estimated *DR* and *ClaDS* metrics using phylogenetic trees comprising either species with available genetic data only or fully sampled squamate phylogenies with phylogenetically informed imputation of missing taxa (*DR* and *ClaDS* imputed).

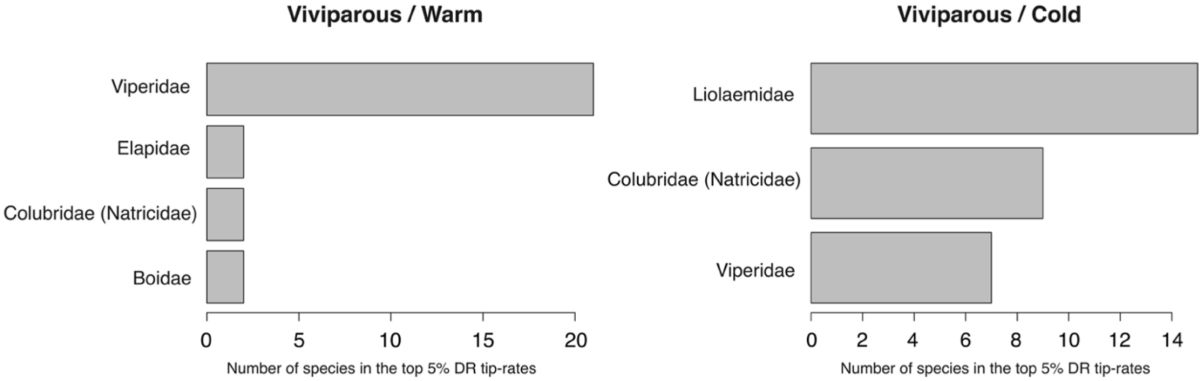


**Fig. S5. Faster diversification rates are concentrated in a small number of squamate families**. The two plots show the contribution of each family to the top 5% of tip-rates among viviparous species in warm and cold environments, with the top 5% calculated separately for each thermal context.

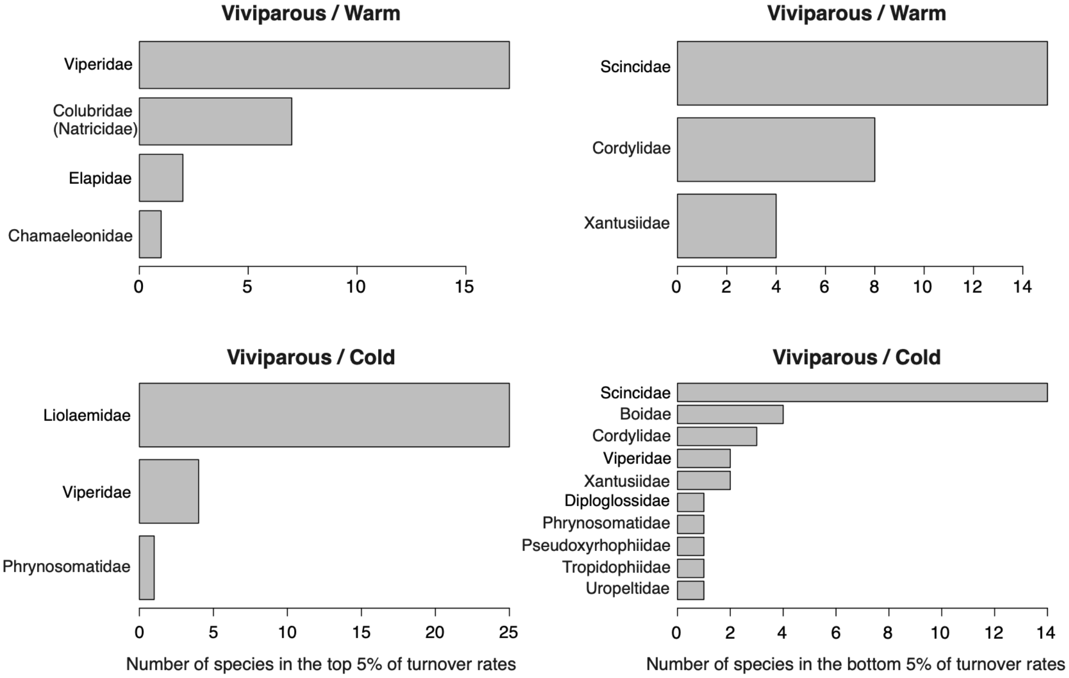


**Fig. S6. Families represented among viviparous species with the highest and lowest turnover rates across thermal environments**. The two plots on the left show the contribution of each family to the top 5% of turnover rates among viviparous species in warm and cold environments, with the top 5% calculated separately for each thermal context. The two plots on the right show the contribution of each family to the bottom 5% of turnover rates among viviparous species in warm and cold environments, with the bottom 5% calculated separately for each thermal context.

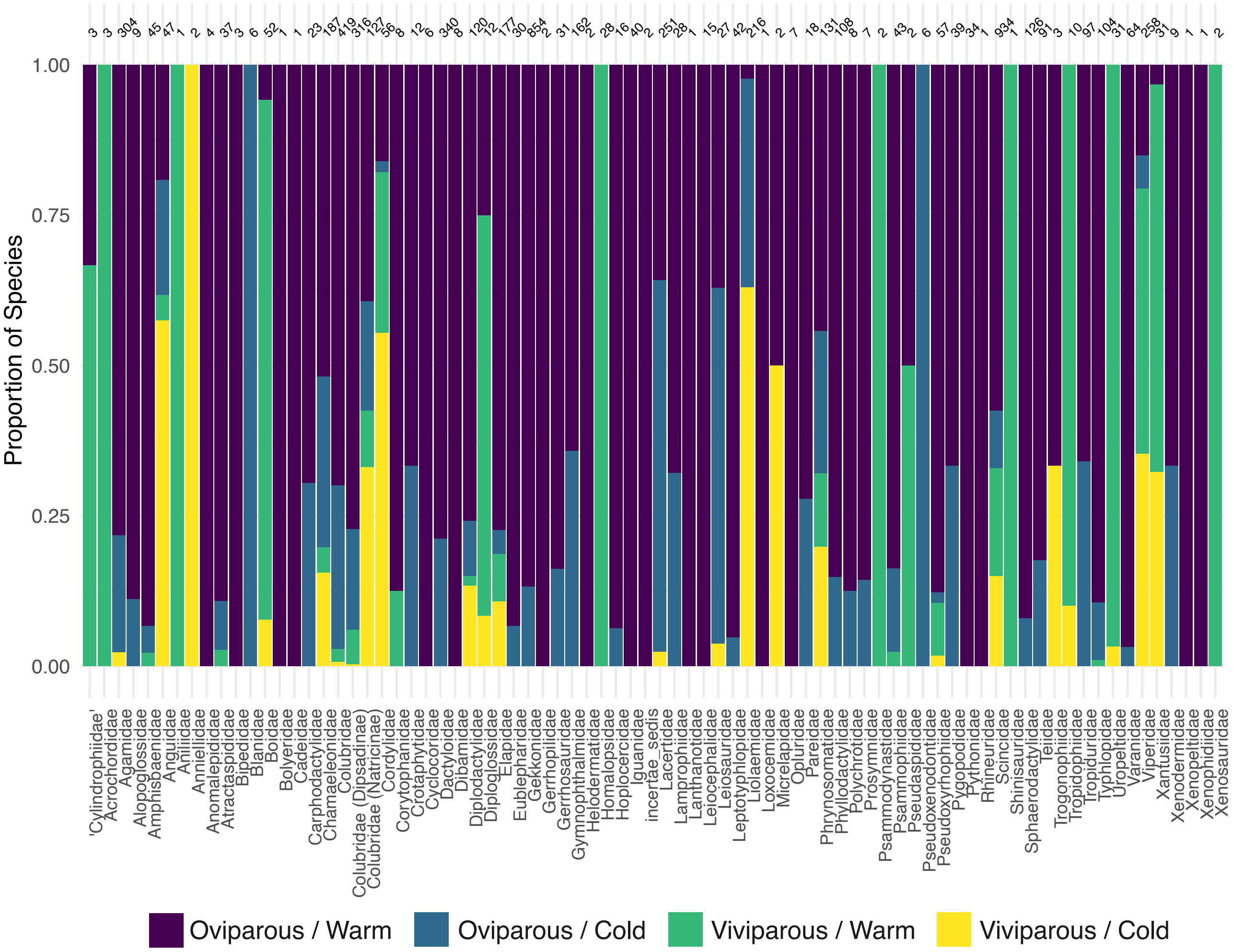


**Fig. S7. Distribution of oviparous and viviparous species across cold and warm environments within squamate families**. Bars show the proportion of species in each reproductive mode-environment category per family; numbers above bars indicate sample sizes.

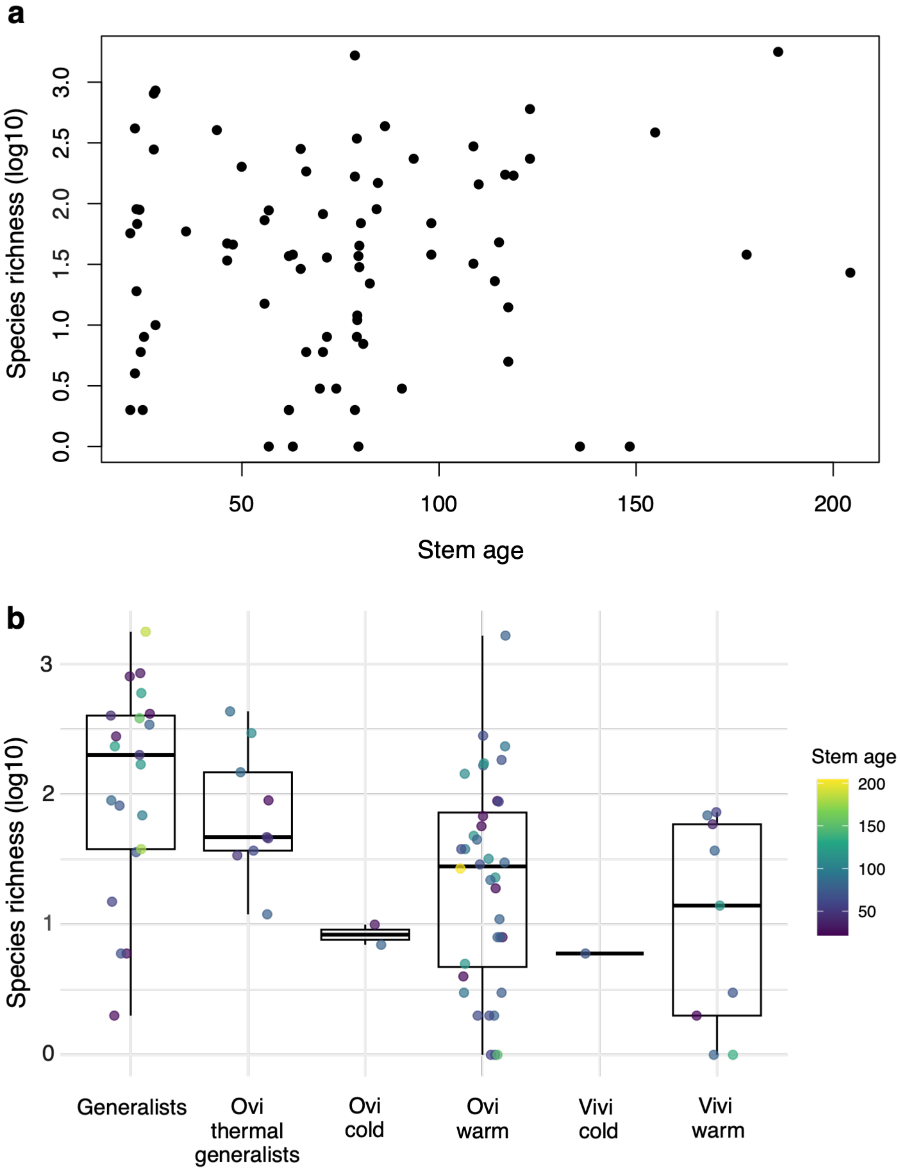



**Fig. S8. Species richness across squamate families is not explained by time since divergence**. a) Stem age does not predict species richness across squamate families (PGLS: $P = 0.44$, slope = 0.001, $R^2 = 0.007$, lambda = 1e-07). Results when log-transforming stem age remain non-significant ($P = 0.88$, slope = 0.07, $R^2 = 0.0002$, lambda = 0.24). b) Distribution of species richness and corresponding stem ages across families, grouped by the predominant reproductive mode and thermal environment of their constituent species, as defined in Fig. 3 (see main text for further details).

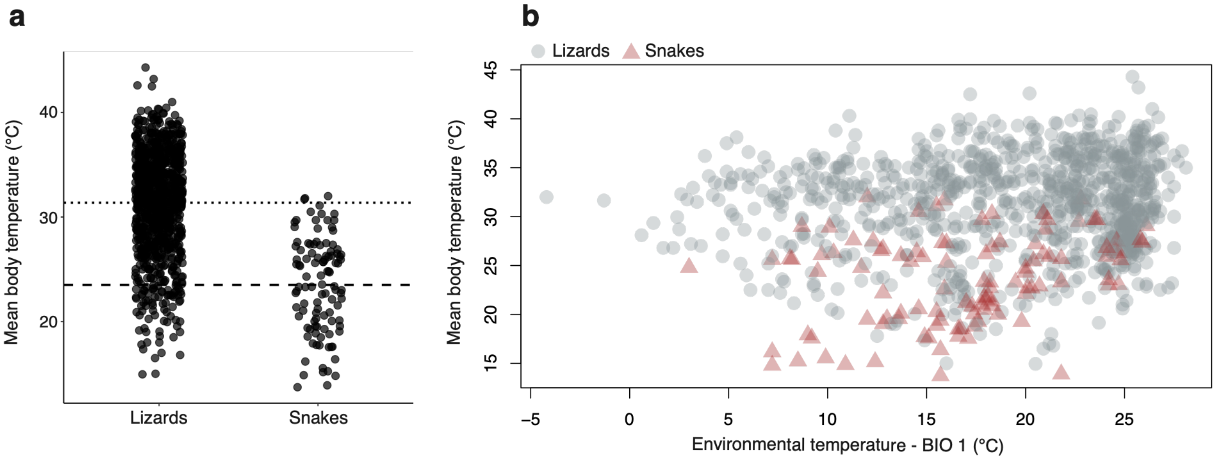



**Fig. S9. Body temperatures differ between lizards and snakes**. Each point represents a species. a) Lizards exhibit higher mean body temperatures than snakes. The dotted line indicates the mean body temperature of lizards (31.0 °C), and the dashed line indicates the mean body temperature of snakes (23.5 °C). b) Snakes exhibit lower body temperatures than lizards across environmental temperatures (see also Figs. S10-11). Sample sizes are N = 949 lizard species and N = 107 snake species.

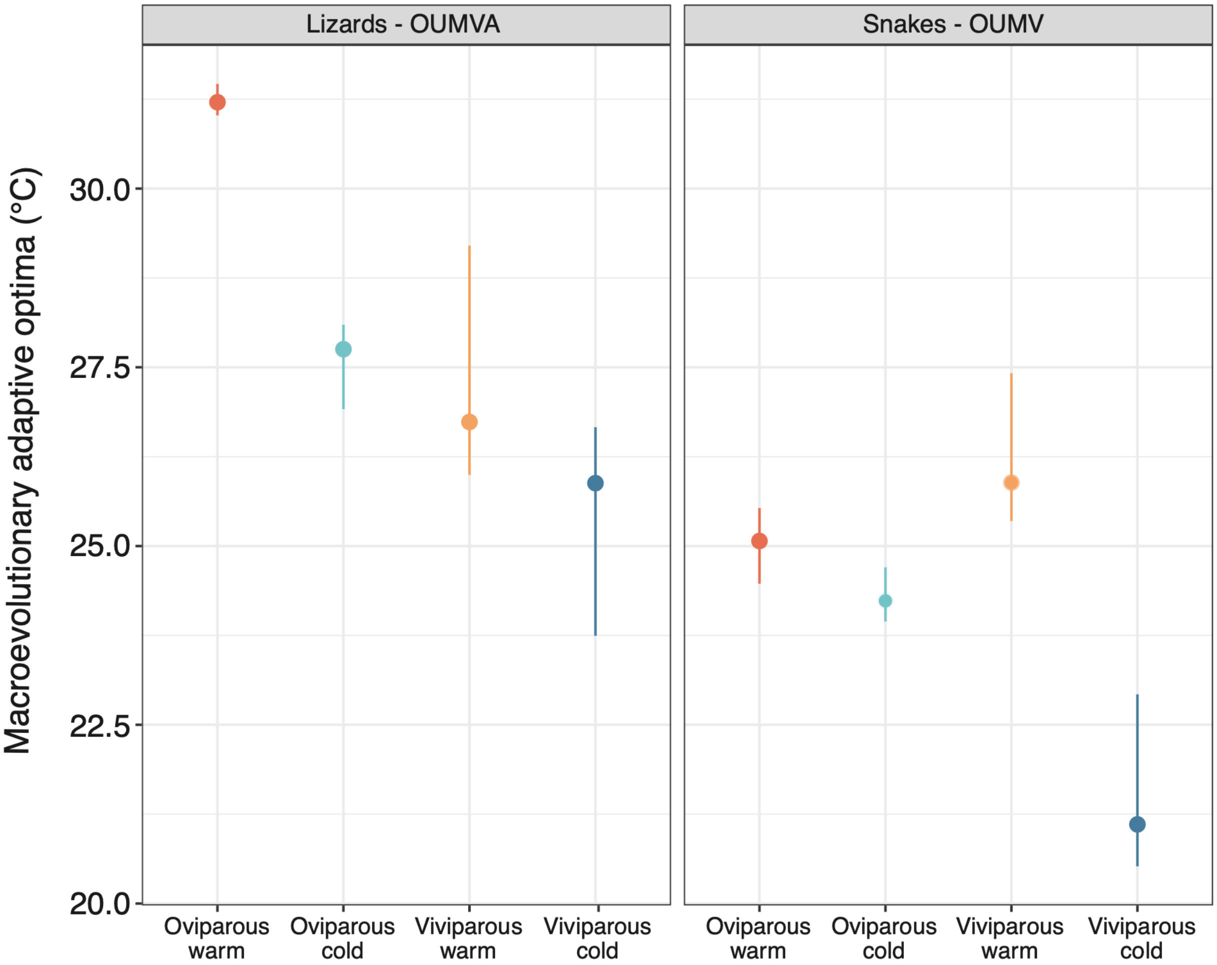


**Fig. S10. Macroevolutionary adaptive optima for body temperature are consistently lower in snakes than in lizards across all thermal-reproductive mode combinations, suggesting that snakes occupy a generally cooler physiological regime**. Vertical lines represent the distribution estimates across 10 stochastic maps. For each simmap, we fitted the BM1, BMS, OU1, OUM, OUMV, OUMA, and OUMVA models separately for lizards and snakes, allowing thermal-reproductive mode combinations to differ in phenotypic optima, evolutionary rates, and/or the strength of selection. The best-supported models ($\Delta$AICc > 2) were OUMVA for lizards and OUMV for snakes, indicating that body temperature optima differ among thermal-reproductive mode combinations in both groups, whereas the strength of selection varies among regimes only in lizards. The particularly low optimum estimated for viviparous snakes from cold environments is largely driven by a macroevolutionary shift toward the lowest body temperature optimum identified across squamates, occurring within a subclade of garter snakes (*Thamnophis*, Figure S11 and Table S4). Unlike the *MCMCglmm* analyses presented in Fig. 4a, *OUwie* does not account for body size, which can also be an important predictor of body temperature in ectothermic vertebrates.

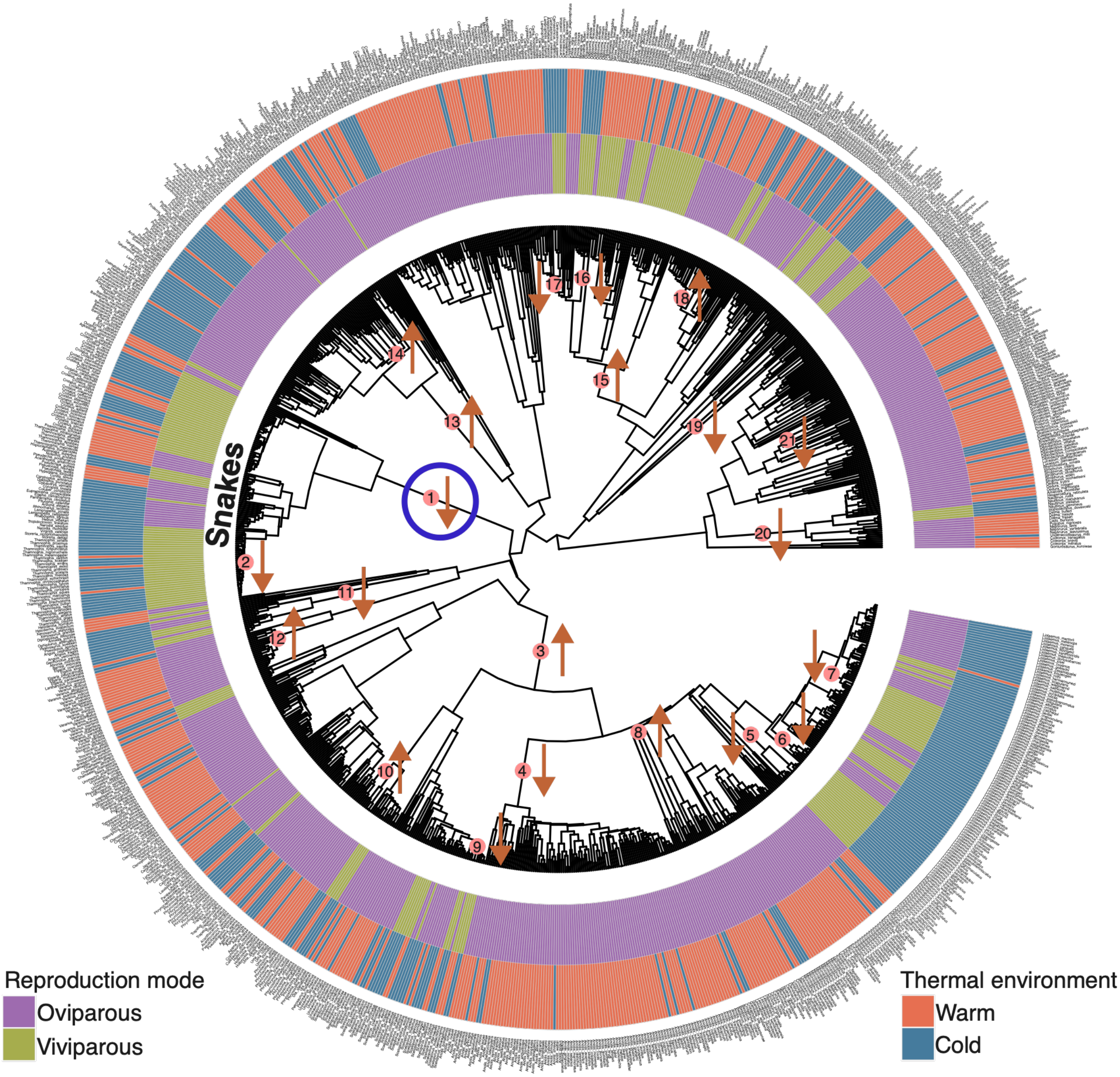


**Fig. S11. Macroevolutionary shifts in body temperature across squamates**. In snakes, viviparity appears to have evolved largely within an already low-temperature physiological regime. In lizards, shifts toward lower body temperatures are often associated with repeated origins of viviparity in cold environments. Red dots correspond to shifts toward new body temperature optima, and arrows indicate the direction of magnitude (increases or decreases). Blue circle denotes the origins of snakes. The numbers correspond to those in Table S4.

**Table S1. Discrete character evolution model comparisons for reproductive mode across thermal environments.** Model comparisons indicate that transition rates between oviparity and viviparity differ between cold and warm environments (Model 1). Adding up to four hidden states significantly improved model fit, revealing additional, less frequent evolutionary pathways contributing to the evolution of live birth in squamates. Model comparisons were conducted using the R package *CorHMM*. Gray shading indicates the best-supported models.

| | Model | AICc | ΔAICc |
|---|---|---|---|
| No hidden states | Model 1 | 6638.401 | 0 |
| | Model 2 | 6658.373 | 19.972 |
| | Model 3 | 6656.713 | 18.312 |
| | Model 4 | 6681.422 | 43.021 |
| | Model 5 | 6891.16 | 252.759 |
| With hidden states | Model 1 + 1 hs | 6323.676 | 177.47 |
| | Model 1 + 2 hs | 6281.158 | 134.952 |
| | Model 1 + 3 hs | 6164.216 | 18.01 |
| | Model 1 + 4 hs | 6146.206 | 0 |
| | Model 1 + 5 hs | 6152.956 | 6.75 |

**Table S2. Phylogenetic regression of tip-speciation rates (*DR*, *DR* imputed, *ClaDS*, *ClaDS* imputed) across reproductive modes and thermal environments**. Results are from phylogenetic linear models fitted using the *phylolm* R package. The reference category is oviparous lineages occurring in warm environments. Sample size is 6,301 species. Gray shading denotes statistically significant relationships. Title et al. (*3*) estimated *DR* and *ClaDS* metrics using phylogenetic trees comprising either species with available genetic data only or fully sampled squamate phylogenies with phylogenetically informed imputation of missing taxa (*DR* and *ClaDS* imputed).

| | State (vs oviparous / warm) | Estimate | SE | t | p | $\lambda$ | $\sigma^2$ |
|---|---|---|---|---|---|---|---|
| DR stat | Oviparous / cold | 0.0024 | 0.0072 | 0.34 | 0.734 | 0.99 | 0.0019 |
| | Viviparous / warm | 0.0572 | 0.0163 | 3.52 | 0.0004 | | |
| | Viviparous / cold | 0.037 | 0.0154 | 2.4 | 0.0165 | | |
| DR stat (imputed) | Oviparous / cold | 0.001 | 0.0053 | 0.19 | 0.8484 | 0.98 | 0.001 |
| | Viviparous / warm | 0.0402 | 0.0121 | 3.31 | 0.0009 | | |
| | Viviparous / cold | 0.0288 | 0.0115 | 2.49 | 0.0124 | | |
| ClaDS | Oviparous / cold | 0.0098 | 0.0039 | 2.47 | 0.0134 | 0.98 | 0.0006 |
| | Viviparous / warm | 0.0396 | 0.0091 | 4.35 | <0.0001 | | |
| | Viviparous / cold | 0.0381 | 0.0086 | 4.42 | <0.0001 | | |
| ClaDS (imputed) | Oviparous / cold | 0.0036 | 0.0018 | 1.95 | 0.0507 | 0.77 | 0.047 |
| | Viviparous / warm | 0.0227 | 0.0047 | 4.77 | <0.0001 | | |
| | Viviparous / cold | 0.0228 | 0.0044 | 5.1 | <0.0001 | | |

**Table S3. Model comparison of diversification dynamics across squamate lineages differing in reproductive mode and thermal environment (viviparous/cold, viviparous/warm, oviparous/cold, oviparous/warm).** Models 1-5 correspond to the same model structures described for the *CorHMM* analyses, but here they are extended to diversification dynamics by allowing turnover and extinction-fraction parameters to vary among the four observed states. Adding up to three hidden states substantially improved model fit, revealing elevated turnover rates in viviparous lineages occupying cold environments together with pronounced heterogeneity among hidden states. Model comparisons were conducted using the *hisse* R package. See also Fig. 2.

| | Model | AICc | $\Delta$AICc |
|---|---|---|---|
| No hidden states | Model 1 | 52622.64 | 0 |
| | Model 2 | 52643.81 | 21.17 |
| | Model 3 | 52646.66 | 24.02 |
| | Model 4 | 52657.2 | 34.56 |
| | Model 5 | 52756.15 | 133.51 |
| With hidden states | Model 1 + 1 hs | 50432.21 | 532.3269 |
| | Model 1 + 2 hs | 50043.51 | 143.6269 |
| | Model 1 + 3 hs | 49899.88 | 0 |
| | Model 1 + 4 hs | 49996.26 | 96.3769 |

**Table S4. Optima shifts in body temperature and corresponding values ($log_{10}$-transformed and in °C).** Each shift number corresponds to the clades shown in Fig. S11. The ‘root’ represents the ancestral regime of all squamates. Shift magnitude is calculated as the difference between the optimum of a given shift and its immediate ancestor. Each shift defines a thermal regime comprising multiple species.

| | Body temp. optima ($log_{10}$) | Body temp. optima (°C) | Magnitude (°C) | Representative taxa |
|---|---|---|---|---|
| Root | 1.455 | 28.51 | - | |
| Shift 1 | 1.413 | 25.88 | -2.63 | Snakes |
| Shift 2 | 1.301 | 20.00 | -5.88 | Sub-Thamnophis |
| Shift 3 | 1.532 | 34.04 | 5.53 | Pleurodonta |
| Shift 4 | 1.463 | 29.04 | -5.00 | Anolis |
| Shift 5 | 1.495 | 31.26 | -2.78 | Phymaturus |
| Shift 6 | 1.43 | 26.92 | -7.13 | Sub-Liolaemus |
| Shift 7 | 1.492 | 31.05 | -3.00 | Sub-Liolaemus |
| Shift 8 | 1.557 | 36.06 | 2.02 | Sub-Pleurodonta |
| Shift 9 | 1.467 | 29.31 | -4.73 | Sub-Sceloporus |
| Shift 10 | 1.572 | 37.33 | 3.28 | Sub-Phrynosomatids |
| Shift 11 | 1.385 | 24.27 | -4.24 | Abronia & others |
| Shift 12 | 1.528 | 33.73 | 5.22 | Varanus |
| Shift 13 | 1.505 | 31.99 | 3.48 | Atlantolacerta & others |
| Shift 14 | 1.55 | 35.48 | 3.49 | Acanthodactylus & others |
| Shift 15 | 1.517 | 32.89 | 4.37 | Tribolonotus & others |
| Shift 16 | 1.357 | 22.75 | -10.13 | Oligosoma |
| Shift 17 | 1.469 | 29.44 | -3.44 | Carlia & others |
| Shift 18 | 1.54 | 34.67 | 6.16 | Ctenotus |
| Shift 19 | 1.418 | 26.18 | -2.33 | Xantusia & Lepidophyma |
| Shift 20 | 1.37 | 23.44 | -5.07 | Diplodactylus & others |
| Shift 21 | 1.381 | 24.04 | -4.47 | Phyllodactylus & others |
